# Baseline neuronal phenotypes are associated with donor-specific responses to cariprazine, a partial dopamine D3/D2 receptor agonist, in neurons derived from patients with Huntington’s disease

**DOI:** 10.64898/2026.12.14.774080

**Authors:** Anna A. Abbas, Idris J. Jimoh, Iván Fejes, Souha Klibi, Enikő Zakar-Polyák, Dorottya Károlyi, Balázs Kis, Melinda E. Gazdik, Anikó Göblös, Tamás Kováts, Juozas Gordevicius, Tamas L. Horvath, Roger A. Barker, Szabolcs Takáts, Csaba Kerepesi, András Benczúr, Mária Judit Molnár, Karolina Pircs

## Abstract

Huntington’s disease (HD) is a progressive neurodegenerative disorder with limited therapeutic options. Cariprazine (CAR), a dopamine D3/D2 receptor partial agonist, has shown promising symptomatic effects in small off-label studies in HD; however, its cellular effects in HD and the extent of interindividual variability in treatment response remain poorly understood. Here, we investigated the effects of CAR (1 µM, 48 h) in directly reprogrammed induced neurons (iNs) derived from 23 donors, including 10 controls (CTRL), three individuals with premanifest HD (preHD), and 10 patients with manifest HD. In parallel, a real-world registry analysis of an independent, unlinked cohort of 35 CAR-treated HD patients revealed heterogeneous clinical histories and hospitalization patterns. PreHD- and HD-iNs displayed pronounced donor-specific heterogeneity across neuronal morphology, mitochondrial, Kv1.2, and autophagy-lysosomal phenotypes. CAR increased several measures of neuritic morphology in manifest HD-iNs, reduced total *HTT* transcript levels, modulated Kv1.2 signal intensity, increased the number of neuritic p62-positive puncta, and shifted selected MitoTracker-associated phenotypes towards the CTRL reference. To capture the multidimensional cellular response to CAR, we established a global rescue score (GRS) integrating 35 cellular parameters and quantifying the direction and magnitude of treatment-induced phenotypic shifts relative to the untreated CTRL-iNs. Despite group-level responses to CAR, GRS values revealed substantial donor-specific variability, distinguishing cellular responders from non-responders. Exploratory classification analysis identified a combination of three baseline neuronal features - neuritic p62-positive puncta area, MitoTracker-positive puncta number, and MitoTracker-positive puncta area - associated with cellular treatment response. Together, these findings characterize the cellular effects of CAR in HD-iNs, reveal substantial donor-specific variability in treatment response, and identify baseline neuronal phenotypes associated with the direction of the *in vitro* response. Patient-derived iNs thus provide a platform for exploring individual differences in drug responsiveness and supporting personalized drug repurposing research in HD.

## INTRODUCTION

Huntington’s disease (HD) is an autosomal dominant neurodegenerative disorder caused by an expanded CAG repeat in exon 1 of the huntingtin gene (*HTT*) on chromosome 4 [1] resulting in the production of a mutant huntingtin protein (mHTT). In general, longer CAG expansions are associated with earlier disease onset and a more severe clinical course [2,3]. HD typically manifests in mid-adulthood and is characterized by progressive motor, cognitive, and psychiatric symptoms. Chorea is among the most recognizable motor features, while bradykinesia, rigidity, and dystonia become increasingly prominent during disease progression. Cognitive impairment and psychiatric disturbances may precede overt motor features and contribute substantially to reduced independence and quality of life [1,4,5]. All of this links to neuronal dysfunction and death especially in the striatum and cortex.

Both mHTT toxicity and altered wild-type *HTT* function may affect cellular processes essential for neuronal maintenance, including transcriptional regulation, intracellular transport, synaptic activity, mitochondrial homeostasis, and protein degradation [6,7]. Studies using experimental models and postmortem tissue have described mitochondrial dysfunction, oxidative stress, disturbances of neuronal structure, and altered autophagy-lysosomal function as components of HD pathology [8–13]. Autophagy is a lysosome-dependent degradation pathway responsible for the removal of damaged proteins and organelles. Altered *HTT* function may interfere with cargo recognition, autophagosome formation, intracellular transport, and lysosomal degradation [12–14]. However, the extent and detectability of these phenotypes may vary between models, cell types, disease stages, and individual donors.

Dopaminergic signaling also changes during HD progression. Increased dopaminergic activity may contribute to hyperkinetic features in early or premanifest stages, whereas reduced dopamine signaling is associated with hypokinetic features in later stages [15–17]. Striatal dopamine receptor expression is progressively altered with early and continuous reductions in D1 and D2 receptors. D3 receptor signaling may also be relevant to the cognitive, motivational, and psychiatric manifestations of HD because of its distribution in limbic and mesolimbic brain regions [18,19].

Current pharmacological treatments are all symptomatic. Vesicular monoamine transporter 2 inhibitors, including tetrabenazine and deutetrabenazine, can reduce chorea but do not address the underlying disease process and have limited effects on cognitive and psychiatric symptoms [20,21]. Their clinical use may also be restricted by adverse effects such as sedation, parkinsonism, and depression. As an alternative, atypical dopamine antagonists have become more widely used in the clinic given that they help not just with chorea but may help control mood, sleep and food intake. However, they may also have detrimental effects on cognition and quality of life [22,23].

Cariprazine (CAR), on the other hand, is a third-generation antipsychotic that acts as a partial agonist at dopamine D3 and D2 receptors, with preferential affinity for D3 receptors, and also displays partial agonist activity at serotonin 5-HT1A receptors [24,25]. Its partial agonist profile may stabilize dopaminergic signaling under conditions of either excessive or reduced dopamine tone, which could be relevant to the stage-dependent dopaminergic alterations observed in HD [17,26]. CAR is approved for the treatment of schizophrenia and bipolar disorders and has consequently been explored off-label in HD. The efficacy of CAR against predominant negative symptoms in schizophrenia [27], such as reduced motivation, social withdrawal, and anhedonia, provides a rationale for exploring its D3-preferring partial agonism in HD, where altered dopaminergic signaling may contribute to apathy, avolition, mood disturbances, cognitive impairment, and motor symptoms. Modulation of dysregulated frontostriatal dopamine signaling may provide a common symptomatic therapeutic rationale across these disorders, targeting symptoms rather than the underlying disease process. In a small 12-week retrospective Hungarian cohort, low-dose CAR treatment was associated with improvements in apathy, depressive symptoms, verbal fluency, information processing speed, chorea, and dystonia [28,29]. Preclinical evidence further suggests that the effects of CAR extend beyond receptor-level signaling to neuronal excitability, network activity, and cognitive-related functions [30–32]. These observations do not establish disease-modifying efficacy, but they provide a rationale for investigating the cellular effects of CAR in HD. The present study therefore focused on CAR-associated cellular responses in an acute *in vitro* model, complemented by a separate descriptive analysis of real-world registry-derived clinical data from people with HD on this therapy.

Patient-derived neuronal models provide an opportunity to examine treatment responses in the context of individual genetic backgrounds. However, modeling HD is complicated by its late-onset and age-dependent nature. Neurons generated through induced pluripotent stem cell (iPSC) differentiation undergo substantial epigenetic rejuvenation and may consequently lose age-associated molecular characteristics relevant to neurodegeneration [33,34]. Direct neuronal conversion provides an alternative approach in which fibroblasts are converted into induced neurons (iNs) without passing through a pluripotent state. Directly converted iNs can retain some donor-age-associated epigenetic and transcriptional features and have therefore been used to investigate late-onset neurological disorders [35–39]. A direct conversion system based on the expression of *ASCL1* and *BRN2* combined with *REST* suppression has previously been applied to HD fibroblasts [40]. The resulting patient-derived iNs retain some donor-associated and age-related characteristics and exhibit some disease-relevant cellular alterations [40,41], although the individual phenotypes can vary substantially between donors.

Previous studies have implicated alterations in neuronal morphology, mitochondrial homeostasis, autophagy-lysosomal function, ion-channel-related processes, and the expression of genes involved in *HTT* and dopaminergic signaling in HD pathogenesis [6–13,15,16,18,19]. However, it remains unclear how CAR could affect these cellular and molecular processes in patient-derived HD-iNs. Furthermore, the variability between donor-derived neuronal cultures raises the question of whether CAR-associated cellular responses differ among donors and whether baseline neuronal characteristics are associated with the direction of the *in vitro* response before drug exposure.

The present study therefore aimed to characterize the molecular and cellular effects associated with CAR treatment in directly converted neurons from control individuals (CTRL-iNs), premanifest HD mutation carriers (preHD-iNs), and patients with manifest HD (HD-iNs). We investigated neuronal morphology, mitochondrial and autophagy-lysosomal parameters, Kv1.2-associated phenotypes, and the expression of *HTT*, dopamine receptor genes, and voltage-gated potassium-channel genes. To provide clinical context, a separate retrospective analysis of registry data characterized patient-level clinical histories and hospitalization patterns surrounding the first documented CAR dispensing. At the donor level, we examined the magnitude and direction of CAR-associated cellular responses and then assessed whether baseline neuronal features could be combined in an exploratory model to distinguish GRS-defined cellular response profiles within the studied cohort.

## METHODS

### Cell culture

Adult human dermal fibroblast lines were established from surgically obtained skin biopsies by dispase treatment followed by enzymatic digestion of the dermal tissue with type I collagenase, hyaluronidase, and deoxyribonuclease. Following biopsy processing, primary fibroblast cultures were initially maintained in low-glucose Dulbecco’s Modified Eagle Medium (DMEM; Thermo Fisher Scientific) supplemented with 10% fetal bovine serum (FBS; Thermo Fisher Scientific), 1% glutamine (Capricorn Scientific), and 1% penicillin/streptomycin (Thermo Fisher Scientific). The study included fibroblast lines from 23 donors: 10 CTRL, three individuals with preHD, and 10 patients with HD. Premanifest HD was defined as genetically confirmed *HTT* CAG expansion in the absence of clinical motor signs sufficient for a diagnosis of manifest HD, consistent with established UHDRS-based diagnostic criteria [42]. For selected analyses, preHD and manifest HD donors were analysed together (n = 13). Donor age at biopsy ranged from 27 to 78 years in the CTRL group, from 28 to 53 years in the preHD group, and from 31 to 79 years in the manifest HD group. CAG repeat length ranged from 39 to 42 in preHD donors and from 39 to 58 in manifest HD donors (Table 1).

**Table 1.** Demographic and genetic characteristics of study donors.

| **Donor** | **Group** | **Age** | **Sex** | **CAG** |
|---|---|---|---|---|
| C1 | CTRL | 27 | M | NA |
| C2 | CTRL | 29 | F | NA |
| C3 | CTRL | 34 | F | NA |
| C4 | CTRL | 39 | F | NA |
| C5 | CTRL | 44 | M | NA |
| C6 | CTRL | 54 | M | NA |
| C7 | CTRL | 66 | F | NA |
| C8 | CTRL | 69 | F | NA |
| C9 | CTRL | 71 | F | NA |
| C10 | CTRL | 78 | F | NA |
| HD1 | preHD | 28 | F | 39 |
| HD2 | HD | 31 | F | 45 |
| HD3 | HD | 33 | M | 58 |
| **Donor** | **Group** | **Age** | **Sex** | **CAG** |
| HD4 | HD | 38 | M | 52 |
| HD5 | HD | 43 | F | 42 |
| HD6 | HD | 44 | F | 53 |
| HD7 | preHD | 47 | F | 40 |
| HD8 | HD | 50 | M | 50 |
| HD9 | preHD | 53 | F | 42 |
| HD10 | HD | 58 | M | 46 |
| HD11 | HD | 59 | M | 39 |
| HD12 | HD | 61 | M | 41 |
| HD13 | HD | 79 | M | 43 |

For subsequent fibroblast expansion, cells were maintained in high-glucose Dulbecco’s Modified Eagle Medium with GlutaMAX supplement (DMEM; Gibco) supplemented with 10% fetal bovine serum (FBS) and 1% penicillin/streptomycin (Gibco). Cells were passaged upon reaching 80–90% confluency and routinely tested for mycoplasma contamination by PCR using the method described by Uphoff and Drexler [43].

### Lentiviral production

For direct neuronal conversion, the all-in-one third-generation lentiviral vector LV.U6.shREST1.U6.shREST2.hPGK.*BRN2*.hPGK.*ASCL1*.WPRE was used as previously described [36,37,39]. Lentiviral particles were produced in HEK293T cells using standard packaging procedures, as previously described [40]. Viral titers were determined by RT-qPCR. The lentiviral preparations used in this study had titers of 2.51 × 10⁸, 2.84 × 10⁸, 3.33 × 10⁸, and 3.56 × 10⁸ viral particles/mL and were applied at a multiplicity of infection (MOI) of 10 for all neuronal conversions.

### Neuronal conversion

Delta surface-treated 96-well plates (Thermo Fisher Scientific) and T25 culture flasks (Sarstedt) were coated with 0.1% gelatin (Merck) to promote cell attachment. Fibroblasts were seeded at a density of 8,000 cells per well in 96-well plates or 250,000 cells per T25 flask, corresponding to approximately 25,000 cells/cm² and 10,000 cells/cm², respectively, and were allowed to attach overnight in fibroblast culture medium. On the following day, designated as day 1, cells were transduced with the all-in-one neuronal conversion lentivirus at an MOI of 10. From day 3, cells were maintained in early conversion medium (ECM) consisting of NDiff 227 medium (Takara Bio), 1% penicillin/streptomycin (Thermo Fisher Scientific), and the previously described neuronal conversion supplements [40]. Partial medium changes were performed every second day. On day 17, ECM was replaced with late conversion medium (LCM) containing the late-phase supplement set. Partial medium changes were continued every second day until day 27 or 28, when the resulting iNs were used for treatment and downstream analyses.

### Viability test

CTRL and preHD/HD fibroblasts were plated in 96-well culture plates at a seeding density of 15,000 cells/cm². Following cell attachment, the cultures were exposed to CAR at final concentrations of 0.1, 1, 5, 10, 25, or 50 µM for 48 hours under standard culture conditions. A concentrated cariprazine hydrochloride stock (TargetMol) was prepared in dimethyl sulfoxide (DMSO) and further diluted with the appropriate culture medium to obtain the required treatment concentrations. Vehicle-control cultures received the same final amount of DMSO as the drug-treated samples to account for any potential solvent-induced effects.

Cellular viability was assessed using the CellTiter-Glo Luminescent Cell Viability Assay according to the manufacturer’s instructions (Promega) [44]. Luminescence signals were recorded with a CLARIOstar multimode microplate reader (BMG Labtech). Viability values were normalized to the vehicle-treated control cultures, which were defined as 100% viability. Water-treated samples served as a positive cell-death control and represented 0% viability. Statistical evaluation and graphical presentation of the results were performed using GraphPad Prism 10.

### Cariprazine treatment

On conversion day 28, iNs from CTRL, preHD, and manifest HD fibroblast lines were exposed to 1 µM CAR for 48 h. The concentration was selected on the basis of the preceding donor-derived fibroblast viability screen, in which 1 µM CAR did not reduce viability relative to vehicle-treated cultures, and was used as a single exploratory condition for phenotypic screening in iNs. For each donor, matched wells were treated either with CAR or with an equivalent volume of the corresponding vehicle, allowing paired within-donor comparisons. The final DMSO concentration was 0.1% in both CAR-treated and vehicle-control cultures. The treatment solution was prepared in a late-conversion medium and added directly to the cultures without disrupting the neuronal network. At the end of the 48-h exposure period, replicate cultures were processed according to the planned downstream analysis. Plates assigned to imaging experiments were fixed for immunocytochemical (ICC) staining and subsequent high-content automated microscopy (HCA), whereas parallel cultures were collected for total RNA isolation and gene-expression measurements.

### ICC

Immunocytochemical labelling was performed using the previously established protocol [40], with modifications introduced for the 96-well plate format. For mitochondrial imaging, live cultures were incubated with MitoTracker at a 1:1,000 dilution for 15 minutes at 37°C before fixation. Following labeling, the cultures were washed and immediately fixed *in situ* with 4% paraformaldehyde (PFA) for 15 minutes. The fixative was removed by two rinses with DPBS (Capricorn Scientific). Cell membranes were permeabilized for 10 minutes in PBS containing 0.1% Triton X-100 (VWR), followed by blocking for at least 30 minutes in DPBS supplemented with 5% donkey serum (Merck). Primary antibodies diluted in blocking solution were incubated with the cultures overnight at 4°C. On the following day, the cells were washed with DPBS and incubated with the corresponding fluorophore-conjugated secondary antibodies for 2 hours at room temperature. Nuclei were counterstained with DAPI (Merck) at a dilution of 1:1,000 for 15 minutes, followed by a final DPBS wash. Neuronal identity and morphology were assessed using antibodies against TAU and MAP2. Separate immunostaining panels were used for Kv1.2 and the autophagy-lysosomal markers LC3, p62, and LAMP1, as summarized in Table 2.

**Table 2.** Antibodies and fluorescent reagents used for immunostaining.

| **Antibody / reagent** | **Conc.** | **Host** | **Company** | **Catalogue #** | **RRID** |
|---|---|---|---|---|---|
| TAU | 1:500 | Rabbit | GeneTex | GTX130462 | AB_2886280 |
| MAP2 | 1:10,000 | Chicken | Abcam | ab5392 | AB_2138153 |
| LC3B (E5Q2K) | 1:200 | Mouse | Cell Signaling Technology | 83506S | AB_2800018 |
| SQSTM1/p62 [2C11] | 1:500 | Mouse | Abcam | ab56416 | AB_945626 |
| H4A3 LAMP1 | 1:200 | Mouse | DSHB | H4A3-c | AB_2296838 |
| Kv1.2 (KCNA2) | 1:200 | Rabbit | Thermo Fisher Scientific | PA5-144086 | AB_3075300 |
| MitoTracker Deep Red FM | 1:1,000 | N/A | Thermo Fisher Scientific | M22426 | N/A |
| Alexa Fluor 488 AffiniPure Donkey Anti-Mouse IgG (H+L) | 1:200 | Donkey | Jackson ImmunoResearch | 715-545-150 | AB_2340846 |
| Alexa Fluor 488 AffiniPure Donkey Anti-Rabbit IgG (H+L) | 1:200 | Donkey | Jackson ImmunoResearch | 711-545-152 | AB_2313584 |
| Alexa Fluor 647 AffiniPure Donkey Anti-Mouse IgG (H+L) | 1:200 | Donkey | Jackson ImmunoResearch | 715-605-150 | AB_2340862 |
| Alexa Fluor 647 AffiniPure Donkey Anti-Rabbit IgG (H+L) | 1:200 | Donkey | Jackson ImmunoResearch | 711-605-152 | AB_2492288 |
| Cy3 AffiniPure Donkey Anti-Chicken IgY (IgG) (H+L) | 1:200 | Donkey | Jackson ImmunoResearch | 703-165-155 | AB_2340363 |

### HCA

Automated imaging was performed using a CellInsight CX5 High-Content Screening (HCS) Platform (Thermo Fisher Scientific). Neuronal purity, conversion efficiency, and morphology were assessed from images acquired at 10× magnification, whereas subcellular marker measurements were performed using a 20× objective. Image-acquisition parameters were kept constant within each staining panel and experimental batch.

Representative high-resolution immunofluorescence images were acquired separately using a Zeiss Axio Imager M2 with ApoTome 2.0 optical sectioning, a Hamamatsu ORCA-Flash4.0 LT3 camera, and a Plan-Apochromat 63×/1.4 oil-immersion objective. Images were processed in ZEN 2.3, and projections were generated from optical sections covering approximately 2 µm in depth.

### Neuronal purity, conversion efficiency, and morphological analysis

Neuronal purity, conversion efficiency, and morphology were assessed from automated images acquired at 10× magnification, with 25 fields recorded per well, using the Neuronal Profiling analysis module [39]. For neuronal purity and conversion efficiency, DAPI-positive nuclei were first segmented using predefined intensity and size criteria, excluding overlapping nuclei, aggregates, and objects intersecting image boundaries. Neuronal cells were then identified based on TAU fluorescence associated with accepted nuclei. Neuronal purity was calculated as the proportion of TAU-positive cells among accepted DAPI-positive nuclei, whereas conversion efficiency was determined as the ratio of TAU-positive cells to the 8,000 fibroblasts initially seeded per well. Wells containing fewer than 50 TAU-positive cells were excluded from quantitative analyses, although none met this exclusion criterion.

For morphological analysis, TAU-positive neuronal cell bodies and neurites were identified using predefined fluorescence-intensity, size, and shape criteria. Quantified parameters included cell-body area, neurite number, cumulative neurite length, neurite area, neurite width, and branch-point number per cell. The image-analysis workflow and segmentation results were independently validated by a second researcher.

### Quantification of Kv1.2, mitochondrial, and autophagy-lysosomal markers

Kv1.2, MitoTracker, and the autophagy-lysosomal markers LC3, p62, and LAMP1 were quantified in neuronal cell bodies and neurites using the Neuronal Profiling analysis module on images acquired at 20× magnification. Following segmentation of DAPI+ nuclei, neuronal cell bodies and neurites were identified using MAP2 staining for Kv1.2 and mitochondrial analyses, and TAU staining for autophagy-lysosomal markers. Kv1.2 was assessed by total and average fluorescence intensity, while MitoTracker measurements included dot number, cumulative dot area, and fluorescence intensity. For LC3, p62, and LAMP1, dot number and cumulative dot area were quantified separately in neuronal cell bodies and neurites. The autophagy-marker spot-analysis approach was based on the previously reported high-content microscopy method [39]. Segmentation was performed using predefined intensity, size, and shape criteria, excluding nuclear aggregates and objects intersecting image boundaries. Marker-specific detection thresholds were visually validated using images from each conversion batch, and the analysis workflow was independently reviewed by a second researcher. All measurements were normalized to the untreated CTRL reference within the corresponding experimental batch.

### RT-qPCR

Total RNA was isolated from iN cultures using the RNeasy Mini or Micro Kit (Qiagen) according to the manufacturer’s instructions. RNA was reverse-transcribed using the Maxima First Strand cDNA Synthesis Kit, and quantitative real-time PCR was performed with LightCycler 480 SYBR Green I Master mix (Roche) and gene-specific primer pairs. Transcript levels were determined for *HTT*, encoding huntingtin; *DRD1*, *DRD2*, and *DRD3*, encoding dopamine D1, D2, and D3 receptors, respectively; and *KCNA2* and *KCNA3*, encoding the voltage-gated potassium-channel subunits Kv1.2 and Kv1.3 (Table 3). Gene-expression values were normalized separately using *ACTB*, *GAPDH*, and *HPRT* as reference genes. Relative expression was calculated using the comparative ΔΔCt method [39,45]; relative-expression estimates obtained using each of the three reference genes were averaged and expressed relative to the corresponding control condition. For genes analysed using two independent primer pairs (*HTT, DRD1, DRD2*, *DRD3* and *KCNA3*), the corresponding measurements were averaged to obtain a single expression value for each target gene. Exploratory *DRD3* measurements were performed on the same iN samples using the RT-qPCR workflow described above; high Ct values precluded reliable quantitative interpretation. Accordingly, *DRD3* was excluded from formal between-group expression testing and from the 35-parameter integrated phenotypic dataset.

**Table 3.**
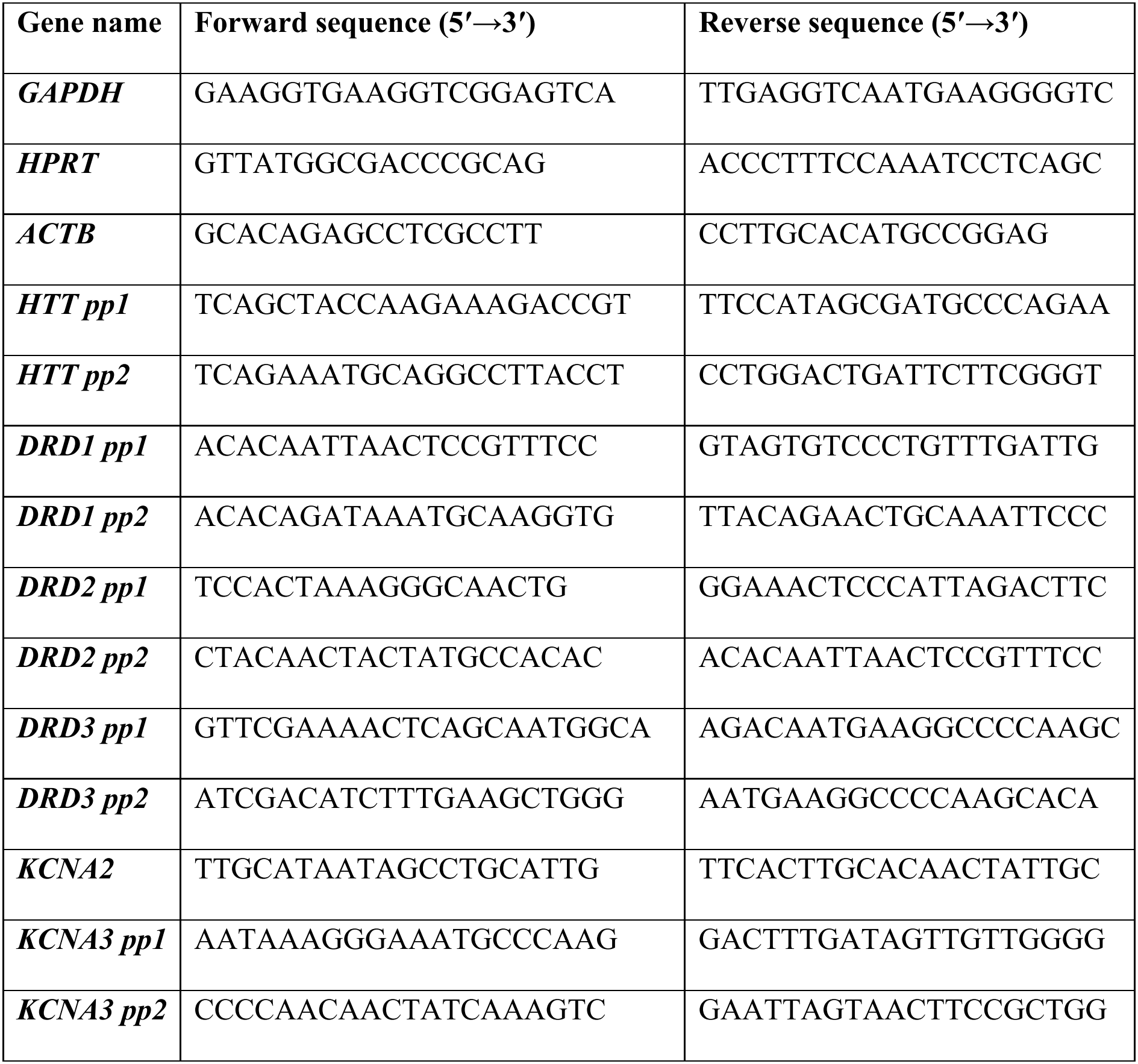
Primer sequences used for quantitative real-time PCR.

### DNA methylation array

DNA methylation profiling was performed on genomic DNA isolated from directly converted iNs using a workflow adapted from [39]. For neuronal samples, conversions were carried out in T25 culture flasks initiated with 250,000 fibroblasts per flask. Genomic DNA was purified using the DNeasy Blood and Tissue Kit (Qiagen) following the manufacturer’s protocol. The extracted DNA was subjected to bisulfite conversion with the EZ DNA Methylation Kit (Zymo Research). Genome-wide DNA methylation analysis was subsequently performed by the SNP&SEQ Technology Platform using the Illumina Infinium MethylationEPIC v2.0 BeadChip according to the manufacturer’s instructions. The generated CpG methylation profiles were used for downstream estimation of epigenetic age and DNA methylation-based telomere length.

### Epigenetic clocks and age acceleration

Epigenetic-clock estimates were generated using the DNA Methylation Age Calculator provided by the Clock Foundation. Principal-component-based robust versions of six DNA methylation estimators were calculated for each sample: the pan-tissue Horvath clock (RobustHorvath1) [46], the Hannum blood-based clock (RobustHannum) [47], the skin-and-blood Horvath clock (RobustHorvath2) [48], PhenoAge (RobustPhenoAge) [49], GrimAge (RobustGrimAge) [50], and the DNA methylation-based telomere-length estimator (RobustDNAmTL) [51]. The robust, principal-component-based implementations were selected to reduce the influence of technical variation associated with individual CpG measurements [52]. For the five epigenetic age estimators, age acceleration was defined as the sample-specific residual obtained by regressing the methylation-derived age estimate on chronological age at biopsy. Positive residuals indicate an older-than-expected epigenetic age, whereas negative residuals indicate a younger-than-expected estimate. For DNAmTL, age-adjusted residuals were calculated separately; these residuals represent deviations in estimated telomere length.

### Cross-parameter heatmaps and correlation analysis

A total of 35 quantitative phenotypic parameters were included in the integrated donor-level analysis. The panel comprised six morphological measurements, five quantifiable target-gene expression measurements, four Kv1.2 intensity measurements, eight MitoTracker measurements, and twelve autophagy-lysosomal measurements (four each for LC3, p62, and LAMP1; Supplementary Table 3). For heatmap visualization, both untreated and CAR-treated values for each parameter were converted to z-scores using the mean and SD of the untreated CTRL group as a common reference. Pairwise Spearman correlations were calculated among phenotypic-domain scores, the global rescue score, chronological age, CAG repeat length, and the five epigenetic age-acceleration measures and the age-adjusted DNAmTL residual. The resulting correlation coefficients were visualized in a correlation-matrix heatmap.

### PCA

For PCA, the 35 untreated baseline parameters were standardized feature-wise using the mean and population standard deviation (ddof = 0) across all 23 donors, independently of the CTRL-referenced scaling used for the heatmaps. PCA was then performed on the resulting 23 × 35 matrix. PCA was used to visualize the principal sources of inter-donor variability and the distribution of CTRL, preHD, and manifest HD lines in a reduced-dimensional space. PCA donor-level component scores and parameter loadings are provided in Supplementary Tables 2 and 3, respectively.

### Clinical registry data and hospitalization analysis

To provide clinical context for the experimental findings, a retrospective, descriptive, register-based analysis was conducted using administrative healthcare data from the Hungarian National Health Insurance Fund Administration (NHIFA; Hungarian acronym: NEAK). The nationwide database covers publicly financed healthcare services and contains longitudinal, de-identified patient-level records from primary, outpatient, and inpatient care, medication prescriptions and dispensings, and demographic records. Diagnoses and medications are classified using ICD-10 and Anatomical Therapeutic Chemical (ATC) codes, respectively [53]. Using records from January 1, 2010, to December 31, 2021, patients with at least one recorded HD diagnosis (ICD-10 prefix G10) in any healthcare setting prior to their first documented CAR dispensing (ATC code N05AX15) were identified (n = 35). The first CAR dispensing date was defined as the individual index date (day 0).

Psychiatric diagnoses, selected non-psychiatric medical conditions, and medication histories were assessed during the 365 days preceding the index date. Diagnostic histories were based on ICD-10 records across all healthcare settings, whereas medication histories were derived from ATC-coded prescriptions, irrespective of dispensing. Code definitions are provided in Supplementary Table 4. Each category was encoded as a binary patient-level indicator based on the presence of at least one corresponding record and visualized as category-specific patient counts and a patient-level presence/absence matrix (Supplementary Fig. 5).

Hospital admissions were assessed within individualized 365-day pre- and post-index windows (days −365 to −1 and 1 to 365, respectively). Admissions were counted as distinct inpatient admission dates, irrespective of diagnosis. Post-index observation ended at day 365, the registered date of death, or December 31, 2021, whichever occurred first. Within-patient differences in admission counts (post-index minus pre-index) were calculated only for patients with complete observation windows (n = 25). The remaining ten patients with shorter follow-up were retained in the descriptive visualization but excluded from the direct comparison (Fig. 4).

All analyses were exploratory and descriptive, without inferential testing or adjustment for potential confounders. Given the administrative nature of NEAK records, the absence of a diagnostic record does not establish the absence of a clinical condition, and documented dispensing does not confirm medication intake or adherence. The registry cohort was not linked to the donors used for the induced neuron (iN) experiments.

### Global rescue score and predictive modelling

To quantify the overall cellular response to CAR, we analysed the same 35 donor-level phenotypic parameters used in the integrated phenotypic analysis. For each parameter, untreated (NT) and CAR-treated values were standardized using the mean and standard deviation of the untreated control (CTRL) donors, providing a common CTRL-referenced scale. For each donor in the combined preHD and HD cohort (*n* = 13; three preHD and ten HD donors), Euclidean distances from the untreated CTRL centroid were calculated separately for the NT and CAR-treated 35-parameter profiles. The global rescue score (GRS) was defined as the difference between these distances: d(NT, CTRL) − d(CAR, CTRL). Positive GRS values indicated a treatment-associated shift towards the CTRL reference (cellular responder profile), whereas non-positive values indicated no improvement or a shift away from the reference (cellular non-responder profile). This score represents a multivariate change in similarity to the CTRL phenotype rather than a direct measure of functional neuronal recovery.

To investigate whether baseline characteristics were associated with the direction of CAR response, 43 candidate predictors were considered: 35 untreated phenotypic variables, donor age, sex, five epigenetic age-acceleration measures, and one age-adjusted DNAmTL residual. Cellular response status was defined according to the GRS, with positive values classified as responder profiles and non-positive values as non-responder profiles. An exploratory leave-one-out cross-validation (LOO-CV) procedure was applied to the 13 donors. In each fold, one donor was held out, and predictor standardization was performed using only the remaining 12 training donors. An L1-regularized logistic-regression model was then fitted using the training data, with class weights of 0.3 for non-responders and 0.7 for responders to account for the imbalance between the number of responders and non-responders. Feature-selection stability was assessed by examining the frequency with which individual predictors and predictor combinations were retained across the 13 LOO folds.

Based on the aggregated feature-selection results, p62 neurite dot area, MitoTracker neurite dot number, and MitoTracker neurite dot area were selected for a subsequent L2-regularized logistic-regression classifier. These three predictors were held fixed during a separate LOO-CV procedure, in which model fitting and predictor standardization were performed using only the 12 training donors in each fold. Classification performance was summarized using accuracy, sensitivity, and specificity calculated from the held-out predictions. Because the three predictors were selected based on feature-selection results aggregated across the full cohort, the resulting classification performance was interpreted as exploratory, post-selection within-cohort performance rather than an unbiased estimate of generalization to independent donors. The three features were fixed after aggregating selection frequencies from the full set of L1 training folds; they were not re-selected within an outer validation loop.

### Statistical analysis

For imaging-based comparisons, measurements from replicate wells were averaged within each donor and treatment condition before statistical analysis; the donor was the independent unit of analysis. Cross-sectional comparisons among CTRL, preHD, and HD groups were performed using one-way ANOVA followed by Dunnett’s multiple-comparisons test or Tukey’s HSD test, as appropriate. Paired NT-CAR comparisons were analysed using a paired t-test or Wilcoxon signed-rank test based on Shapiro-Wilk normality testing. Given the number of phenotypic endpoints examined, results from individual endpoint tests were interpreted as exploratory. Associations among cellular parameters, age, CAG repeat length, epigenetic age acceleration, and the global rescue score were assessed using Spearman correlation. PCA was performed on baseline parameters standardized across all 23 donors. Predictive modelling was performed using regularized logistic regression and leave-one-out cross-validation as described above. For the exploratory 43-variable models, L1 regularization was used for feature selection, whereas the final three-feature classifier used L2 regularization to retain all three selected predictors while limiting coefficient magnitude. Classification performance was summarized by accuracy, sensitivity, and specificity from the held-out LOO predictions. Fold-specific odds ratios were calculated as exp(β) from the standardized L2-model coefficients. CAR-NT changes in the three selected imaging features were compared between cellular responders and non-responders using exact two-sided Mann-Whitney U tests. The CAG-age product (CAP) was calculated as age at biopsy × (expanded CAG-repeat length − 33.66) [54]. Linear regression was used to assess associations between CAP and the GRS, as well as CAR − NT changes in the three selected neuritic features. These exploratory regression analyses were two-sided, without multiple-comparison adjustment.

## RESULTS

### Direct conversion of donor fibroblasts into iNs

Dermal fibroblasts from 10 CTRL, 3 preHD, and 10 HD donors were directly converted into iNs. Donor age ranged from 27 to 79 years, while CAG-repeat lengths ranged from 39 to 42 in preHD and from 39 to 58 in HD donors. Fibroblasts were converted using a single lentiviral vector expressing *ASCL1* and *BRN2*, together with two shRNAs targeting *REST*, following our previously established protocol (Fig. 1a). This approach generates directly converted neurons that can retain some donor-age-associated features and has previously been used to model neuronal and autophagic alterations in HD [39,40].

**Figure 1.**
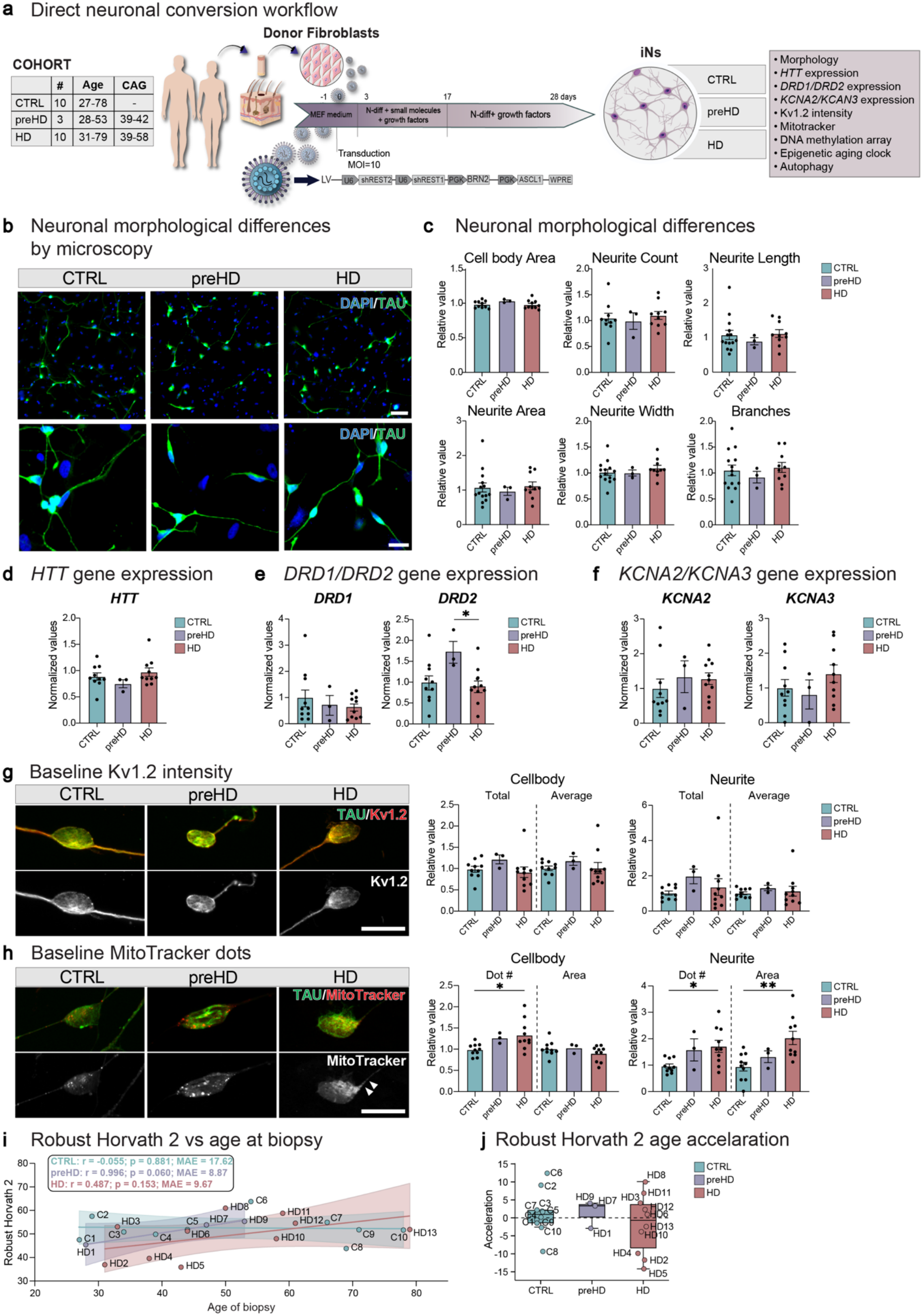
Direct neuronal conversion, baseline neuronal phenotypes, gene expression, mitochondrial features, and epigenetic age in CTRL-, preHD-, and HD-iNs. **(a)** Schematic representation of direct neuronal conversion, including lentiviral *REST* knockdown and *BRN2*/*ASCL1* expression, followed by phenotypic, molecular, mitochondrial, and epigenetic analyses; donor age and CAG-repeat ranges are indicated. **(b)** Representative images of CTRL-, preHD-, and HD-iNs labelled for TAU (green) and DAPI (blue) at low and high magnification. Scale bars: 100 µm (upper row) and 50 µm (lower row). Three wells were analysed per donor (CTRL, 30 wells; preHD, 9 wells; HD, 30 wells). **(c)** Cell-body area, neurite count, length, area, width, and branch-point number. (d) *HTT* transcript expression. (e) *DRD1* and *DRD2* transcript expression. (f) *KCNA2* and *KCNA3* transcript expression. **(g)** Representative Kv1.2 images (scale bar: 20 µm) and measurements of total and average fluorescence intensity in neuronal cell bodies and neurites (35 wells from 23 donor lines). **(h)** Representative MitoTracker images (scale bar: 20 µm) and measurements of dot number and dot area in neuronal cell bodies and neurites (35 wells from 23 donor lines). **(i)** Robust Horvath 2 DNA methylation age versus chronological age at biopsy, with group-specific regression lines, confidence intervals, correlation coefficients, p values, and mean absolute errors. **(j)** Robust Horvath 2 age-acceleration estimates. Each plotted point represents one donor (CTRL, *n* = 10; preHD, *n* = 3; HD, *n* = 10). Group summaries are shown as mean ± SEM. One-way ANOVA with Tukey’s HSD post hoc comparisons and family-wise error correction was used where indicated; \**p* < 0.05, \*\**p* < 0.01.

Successful conversion was confirmed by TAU immunostaining (Fig. 1b). The number of DAPI+ nuclei, neuronal purity, and conversion efficiency were comparable among CTRL-, preHD-, and HD-iNs (Supplementary Fig. 1a). Neuronal purity was calculated as the proportion of TAU+ cells among all DAPI+ cells, whereas conversion efficiency was defined as the number of TAU+ neurons relative to the number of fibroblasts initially seeded.

### Donor-specific variability in iN morphology

Neuronal morphology was assessed by TAU-based HCA. Cell-body area, neurite count, neurite length, neurite area, neurite width, and branch number did not differ significantly among the three groups (Fig. 1c). preHD-iNs nevertheless showed numerically lower mean neurite length, area, and branch number than CTRL- and HD-iNs.

Analysis of individual donor profiles revealed substantial heterogeneity (Supplementary Fig. 1c). Some HD-iNs displayed reduced neuritic complexity, whereas others showed CTRL-like or increased morphological values. Similar donor-dependent variability in HD-iN morphology has been reported previously [40]. Overall, neuronal morphology was not uniformly affected by disease status but varied considerably among donors.

### Expression of HTT, dopamine-receptor, and potassium-channel genes in iNs

*HTT* expression did not differ significantly among CTRL-, preHD-, and HD-iNs, although preHD-iNs showed numerically lower mean expression than the other groups (Fig. 1d). *DRD1* expression was comparable across groups, whereas *DRD2* expression was significantly elevated in preHD-iNs compared with HD-iNs (Fig. 1e).

Expression of *KCNA2* and *KCNA3*, encoding Kv1.2 and Kv1.3, respectively, did not differ significantly among groups (Fig. 1f). *KCNA3* expression showed numerically higher mean expression in HD-iNs, accompanied by considerable inter-donor variability. Together, these data indicate no consistent group-level alterations across the analyzed genes, apart from the difference in *DRD2* expression between preHD- and HD-iNs.

### Donor-specific variability in baseline Kv1.2 intensity in iNs

Baseline Kv1.2 immunofluorescence intensity was quantified separately in neuronal cell bodies and neurites (Fig. 1g). Cell body total and average intensities were comparable among CTRL-, preHD-, and HD-iNs. Total neuritic Kv1.2 intensity was numerically higher in preHD-iNs, whereas HD-iNs showed an intermediate level.

Donor-level analysis revealed marked variability, particularly among HD-iNs (Supplementary Fig. 1d). Most samples remained within the CTRL range, while individual HD samples, most prominently HD12, showed markedly elevated Kv1.2 intensity. Overall, baseline Kv1.2 levels were characterised primarily by donor-specific variability rather than a consistent disease-stage-dependent alteration.

### Altered baseline mitochondrial phenotype in HD-iNs

MitoTracker-positive dot number and area were quantified at baseline in neuronal cell bodies and neurites (Fig. 1h). HD-iNs showed a significant increase in cell-body dot number relative to CTRL-iNs, whereas preHD-iNs displayed a smaller, non-significant elevation. Cell-body dot area remained comparable among groups.

In neurites, both MitoTracker-positive dot number and area were significantly elevated in HD-iNs relative to CTRL-iNs. preHD-iNs showed values between those of the CTRL and HD groups, but these differences were not significant. Donor-level analysis revealed substantial variability, particularly among HD samples, with a subset displaying markedly elevated mitochondrial measurements while others remained within the CTRL range (Supplementary Fig. 1e). Overall, these findings indicate an altered baseline MitoTracker-associated phenotype in HD-iNs, particularly within neuritic compartments.

### Epigenetic age estimates vary among donor-derived iNs

The relationship between DNA-methylation age in the converted iNs and chronological age at biopsy was assessed using the Robust Horvath 2 clock (Fig. 1i). No significant association was observed in CTRL-iNs or in HD-iNs, while the apparent positive correlation in preHD-iNs should be interpreted cautiously given the small group size (*n* = 3). Epigenetic age acceleration also did not differ significantly among groups (Fig. 1j), with HD-iNs showing the broadest inter-donor variability. Overall, epigenetic age-related measures were characterized primarily by donor-specific variability rather than a consistent disease-associated shift.

### Autophagy-related alterations in iN processes

As impaired neuronal autophagy and autophagic-vesicle transport have previously been demonstrated in directly converted HD-iNs [39], we examined the distribution of LC3-, p62-, and LAMP1-positive structures in cell bodies and neurites. Cell-body measurements of all three proteins were largely comparable among groups, although LAMP1-positive area tended to be lower in HD-iNs than in preHD-iNs (*p* = 0.0502; Supplementary Fig. 1f). More pronounced differences were observed in neurites. LC3-positive area was increased in preHD-iNs compared with CTRL- and HD-iNs, whereas p62 measurements did not differ significantly. Neuritic LAMP1-positive dot number and area were reduced in HD-iNs, particularly compared with preHD-iNs. These results support the presence of compartment-specific autophagy-lysosomal alterations in HD-iNs.

### Integrated baseline iN phenotypes reveal marked donor-specific heterogeneity

To determine whether the cellular phenotypes identified across individual assays could be integrated into a broader donor-specific profile, we combined 35 baseline parameters spanning neuronal morphology, mitochondrial features, Kv1.2 intensity, autophagy-lysosomal markers, and gene expression, and examined these alongside donor age, CAG-repeat length, five epigenetic age-acceleration measures, and an age-adjusted DNAmTL residual (Fig. 2a). Cellular measurements were expressed as z-scores relative to the untreated CTRL reference, allowing direct comparison of deviations across biological domains. The resulting landscape revealed pronounced inter-donor heterogeneity. Rather than showing a uniform HD-associated profile, individual donors displayed distinct combinations of increased and decreased parameters across the different cellular domains. This heterogeneity was also evident in the PCA, where CTRL-, preHD-, and HD-iNs substantially overlapped (Fig. 2b). PC1 and PC2 accounted for 22.6% and 15.9% of the total variance, respectively, but neither component clearly separated donors according to disease status. MitoTracker and Kv1.2 measurements were among the strongest contributors to both principal components, together with selected morphological and autophagy-related parameters (Fig. 2c). Thus, the integrated analysis did not identify a single baseline phenotype shared by preHD- and HD-iNs, but instead highlighted substantial donor-specific variation across multiple cellular domains.

**Figure 2.**
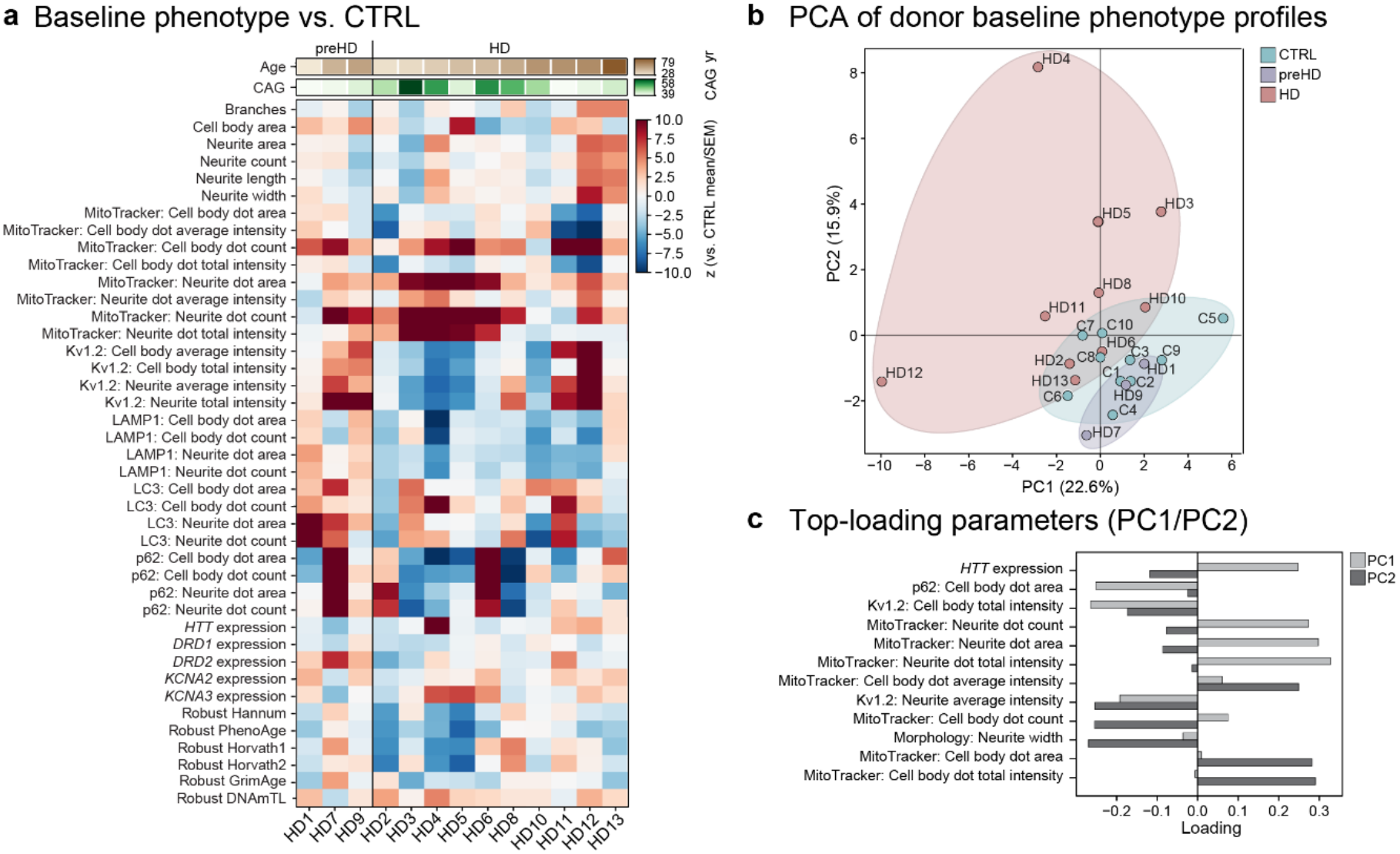
Integrated baseline phenotypic heterogeneity in preHD- and HD-iNs. **(a)** Baseline phenotype matrix of the 13 preHD and HD donors (HD1–HD13), showing 35 untreated cellular parameters covering neuronal morphology, mitochondria, Kv1.2, autophagy-lysosomal markers, and gene expression, together with age, CAG-repeat length, five epigenetic age-acceleration measures, and an age-adjusted DNAmTL residual. Cellular measurements are expressed as z-scores relative to the untreated CTRL reference. **(b)** Principal component analysis (PCA) of the 35 baseline parameters standardized across all 23 donors; donor groups and individual donor labels are indicated, and axis labels show explained variance. **(c)** Parameter loadings for the first two principal components.

### CAR modulates neuritic morphology in HD-iNs

Cell viability testing in donor-derived fibroblasts showed that 1 µM CAR did not reduce viability relative to vehicle treatment, with no significant differences among CTRL, preHD, and HD groups (Supplementary Fig. 1b). These findings indicated no detectable cytotoxic effect of the selected 1 µM CAR concentration under the tested conditions. The concentration was selected on this basis and was not intended to model human brain exposure. We next examined whether CAR could modify neuronal phenotypes in preHD- and HD-iNs. While preHD-iNs showed no significant morphological response, CAR significantly increased neurite length, count, area, and width in manifest HD-iNs, whereas cell-body area and branch number remained unchanged (Fig. 3c). In CTRL-iNs, CAR significantly increased neurite length and width while leaving cell-body area, neurite count, neurite area, and branch number unchanged (Supplementary Fig. 2a). Thus, significant CAR-associated morphological changes were observed across more parameters in manifest HD-iNs than in CTRL-iNs, while no significant changes were detected in preHD-iNs.

**Figure 3.**
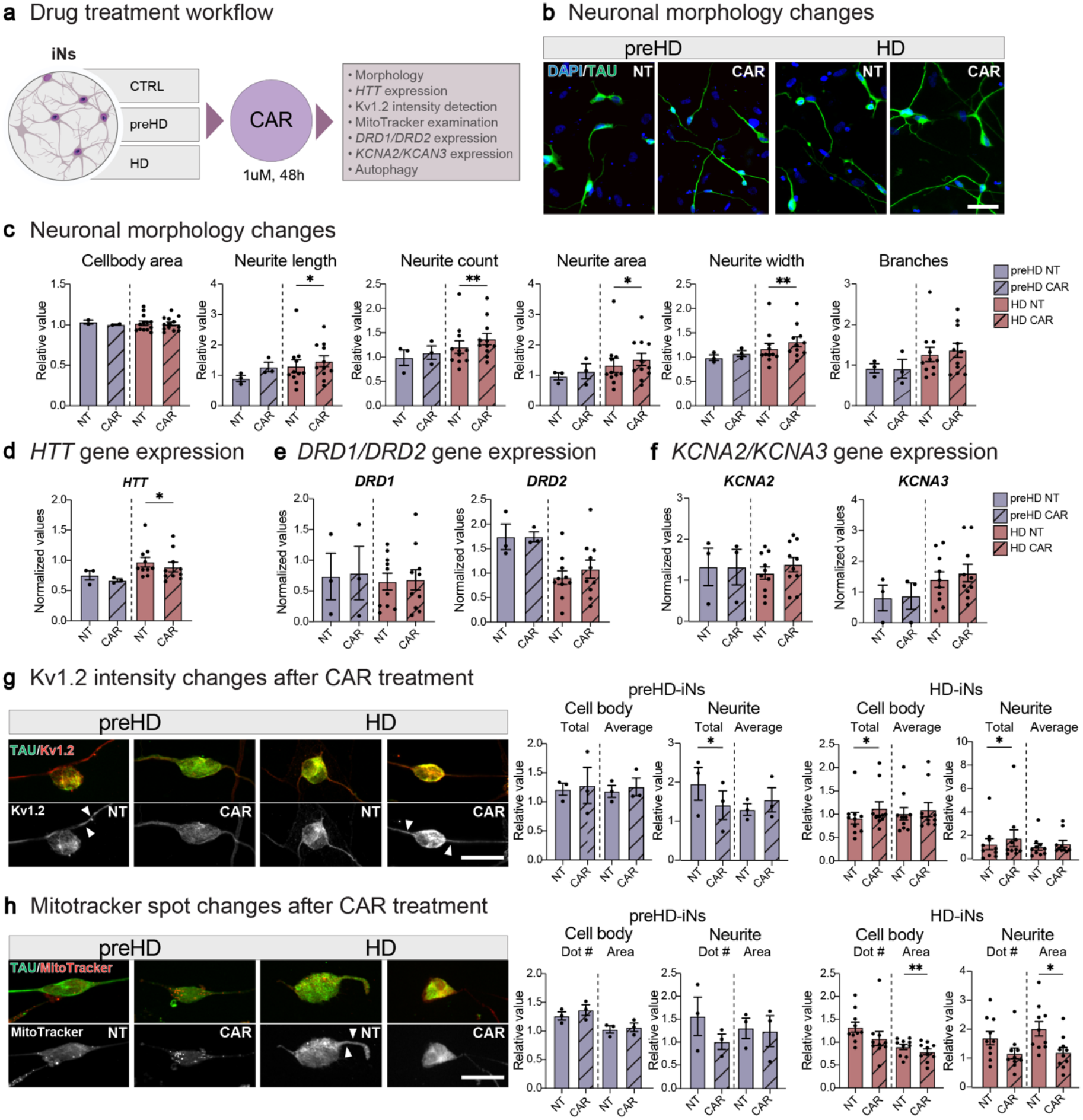
CAR treatment modulates neuronal morphology, *HTT* expression, Kv1.2 intensity, and mitochondrial phenotypes in preHD- and HD-iNs. (a) Experimental workflow for 48-h treatment of CTRL (*n* = 10), preHD (*n* = 3), and HD-iNs (*n* = 10) with 1 µM CAR, followed by morphology, gene-expression, Kv1.2, mitochondrial, and autophagy-lysosomal measurements. **(b)** Representative fluorescence microscopy images of untreated (NT) and CAR-treated preHD- and HD-iNs (scale bar: 50 µm). **(c)** Quantification of neuronal morphology (cell-body area, neurite length, count, area, width, and branch points). Morphological analysis used three wells per donor and condition (39 NT and 39 CAR-treated wells in total across the 13 donors). (d) *HTT* transcript expression. (e) *DRD1* and *DRD2* expression. (f) *KCNA2* and *KCNA3* expression. **(g)** Representative Kv1.2 images (scale bar: 20 µm) and cell-body and neurite fluorescence-intensity measurements (20 wells per treatment condition across the 13 donors). **(h)** Representative MitoTracker images (scale bar: 20 µm) and cell-body and neurite dot-number and dot-area measurements (20 wells per treatment condition across the 13 donors). Each plotted point represents one donor (preHD, *n* = 3; HD, *n* = 10); summary values are mean ± SEM. Paired NT-CAR comparisons were assessed with paired t-tests for normally distributed differences or Wilcoxon signed-rank tests otherwise; \**p* < 0.05, \*\**p* < 0.01. White arrowheads in panels (g) and (h) highlight regions with more pronounced differences in Kv1.2 and MitoTracker fluorescence in the representative images.

**Figure 4.**
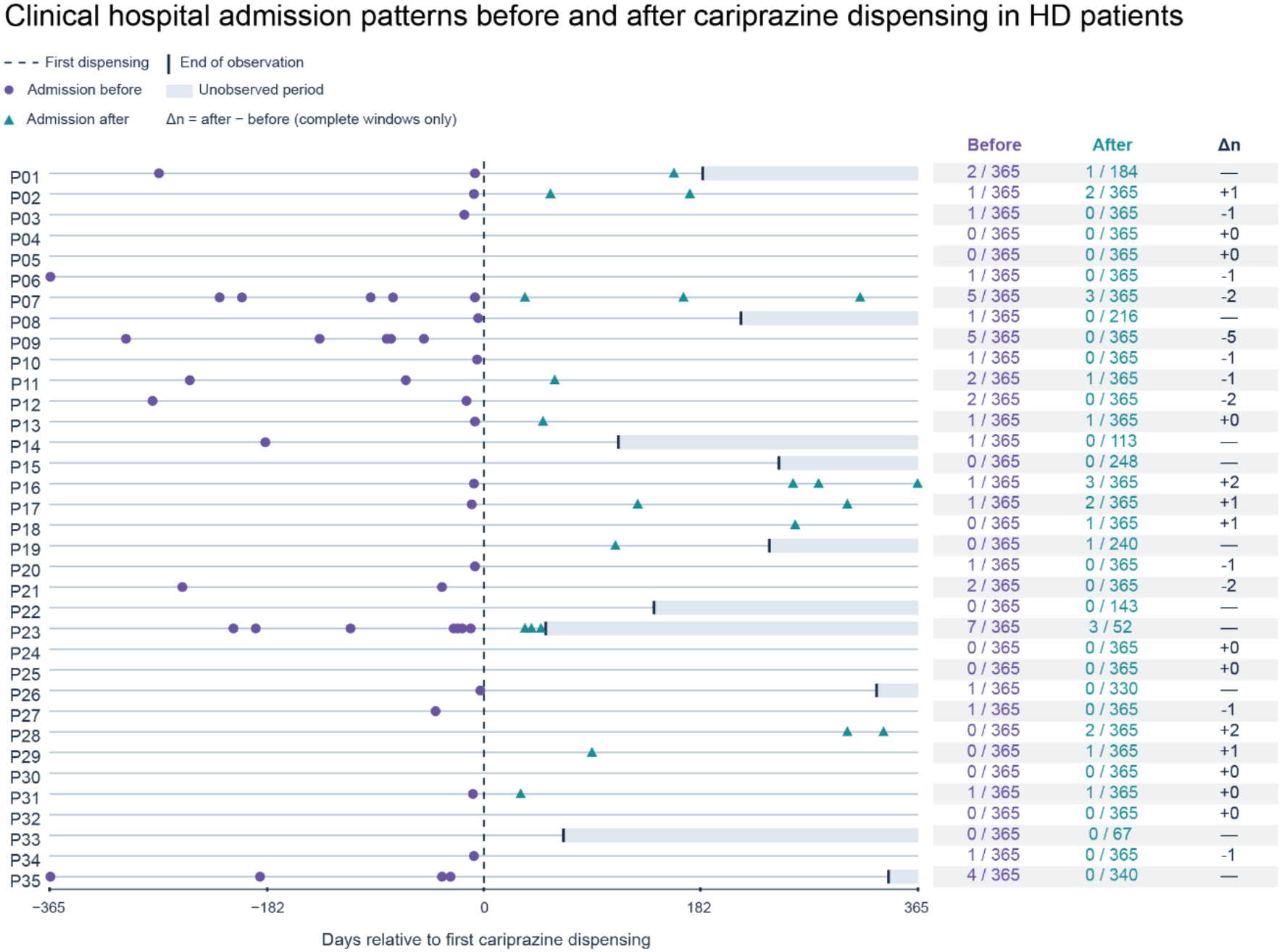
Hospital admission patterns before and after first CAR dispensing in HD patients. Individual timelines of hospital admissions recorded in the Hungarian National Health Insurance Fund (NEAK) database for 35 patients with Huntington’s disease. Day 0 represents the first documented CAR dispensing. Purple circles indicate admissions during the preceding 365 days, while teal triangles indicate admissions after dispensing. The dashed vertical line marks the first dispensing date, and vertical solid markers indicate the end of available observation. Grey shading represents periods without available follow-up data. The table on the right shows the number of recorded admissions and observed days before and after dispensing (n/d). The difference in admission counts (Δn) was calculated as after minus before and is presented only for patients with complete 365-day observation periods on both sides of the dispensing date. Dashes indicate that a direct comparison was not available because of incomplete follow-up. These data describe recorded healthcare utilization and do not establish an effect of CAR on hospitalization frequency.

### CAR reduces total HTT transcript levels in HD-iNs

CAR treatment significantly reduced total *HTT* transcript levels in HD-iNs, while no corresponding change was detected in preHD-iNs (Fig. 3d). No corresponding changes were detected in the other transcripts examined: *DRD1* and *DRD2* expression remained unchanged in both groups (Fig. 3e). Similarly, *KCNA2* and *KCNA3* transcript levels were not significantly affected by treatment (Fig. 3f). No significant changes in the analyzed transcripts were detected in CTRL-iNs (Supplementary Fig. 2b-d). Thus, among the genes examined, CAR was associated with reduced total *HTT* expression in manifest HD-iNs.

### Kv1.2 responses show distinct patterns in preHD- and HD-iNs

CAR altered Kv1.2 intensity with distinct compartment- and group-specific patterns. In preHD-iNs, treatment significantly reduced total neuritic Kv1.2 intensity, while cell-body measurements remained unchanged (Fig. 3g). In contrast, HD-iNs showed increased total Kv1.2 intensity in both the cell body and neurites, whereas average intensity values were largely unaffected. No significant effect of CAR on Kv1.2 intensity was detected in CTRL-iNs (Supplementary Fig. 2e).

### CAR modifies the mitochondrial phenotype of HD-iNs

MitoTracker-positive dot number and area were quantified separately in neuronal cell bodies and neurites. CAR did not significantly alter these parameters in preHD-iNs (Fig. 3h). In HD-iNs, however, treatment significantly reduced MitoTracker-positive area in both the cell body and neurites, while dot number remained unchanged. In CTRL-iNs, CAR instead significantly increased MitoTracker-positive cell-body dot number, neurite dot number, and neurite dot area, while cell-body dot area remained unchanged (Supplementary Fig. 2f). Given that untreated HD-iNs displayed elevated mitochondrial measurements, the reduction in MitoTracker-positive area shifted these measurements towards the CTRL reference in manifest HD-iNs. The direction of the mitochondrial response differed between HD- and CTRL-iNs.

### CAR modifies neuritic p62 dot number in HD-iNs

The autophagy-lysosomal response to CAR was more restricted than the morphological and mitochondrial effects. No significant changes in LC3, p62, or LAMP1 measurements were detected in preHD-iNs (Supplementary Fig. 3a–c). In HD-iNs, treatment increased the number of p62-positive dots within neurites, while neuritic p62 area (Supplementary Fig. 3b) and the corresponding LC3 and LAMP1 parameters remained unchanged (Supplementary Fig. 3a,c). In CTRL-iNs, the autophagy-related markers LC3, p62, and LAMP1 were also largely unchanged by CAR; only neuritic LC3 area showed a non-significant trend towards an increase (p = 0.0536; Supplementary Fig. 2g).

### Exploratory correlations among baseline iN features and CAR response

We next examined relationships between baseline cellular measurements, chronological age, CAG-repeat length, epigenetic age acceleration, and subsequent CAR response in the combined preHD and HD cohort (*n* = 13; Supplementary Fig. 4). As expected, the different epigenetic clocks showed strong internal correlations, and Kv1.2 measurements were closely related across neuronal compartments. Several additional nominal associations were observed. Longer CAG-repeat length was associated with lower Kv1.2 intensity and lower *DRD2* expression, while donor age was related to selected Kv1.2 and mitochondrial measurements. *KCNA3* expression and LC3-related parameters also correlated with several epigenetic age estimates. Among the baseline variables examined, Robust Horvath 2 age acceleration showed the strongest nominal association with subsequent CAR response, as quantified by the global rescue score described below. Given the number of comparisons and the small combined preHD and HD cohort, these associations were considered exploratory. Overall, the correlation analysis further emphasized the complex relationships among genetic, age-related, epigenetic, and cellular features across individual preHD and HD donors.

### Clinical characteristics and hospitalization patterns in CAR-treated HD patients

The nationwide registry analysis identified 35 patients with a recorded HD diagnosis preceding their first documented CAR dispensing. During the 365 days preceding CAR dispensing, 30/35 patients had at least one of the assessed psychiatric diagnostic categories recorded. The most frequently documented psychiatric diagnoses were anxiety (18/35), depression (17/35), schizoaffective disorder (12/35), psychosis (9/35), and schizophrenia (8/35), with both depression and anxiety recorded in 12/35 patients. Dementia (5/35), pneumonia (2/35), and dysphagia (1/35) were also documented. Prescriptions for antiepileptic (12/35) and antiparkinsonian (4/35) drugs were recorded. Individual clinical profiles and the frequencies of recorded diagnoses and medication prescriptions are presented in Supplementary Fig. 5.

Complete 365-day observation periods before and after the first CAR dispensing were available for 25/35 patients. Across these 25 patients, the total number of recorded hospital admissions was 27 before CAR dispensing and 17 afterward. The proportion of patients with at least one hospital admission decreased from 16/25 to 10/25. At the individual patient level, 11/25 patients had fewer recorded admissions after CAR dispensing, 6/25 had more, and 8/25 showed no change. Patients with shorter post-dispensing observation periods (10/35) were excluded from the direct comparison but retained in the descriptive visualization. Individual hospitalization timelines and admission counts are presented in Fig. 4.

### Donor-specific CAR responses in preHD- and HD-iNs

To assess inter-individual variability in CAR-associated responses at the cellular level, treatment-induced changes across 35 phenotypic parameters were integrated into a global rescue score (GRS), quantifying whether each preHD- or HD-iN donor shifted towards or away from the untreated CTRL reference (Fig. 5b). Positive scores were classified as cellular responder profiles, whereas non-positive scores were classified as cellular non-responder profiles.

**Figure 5.**
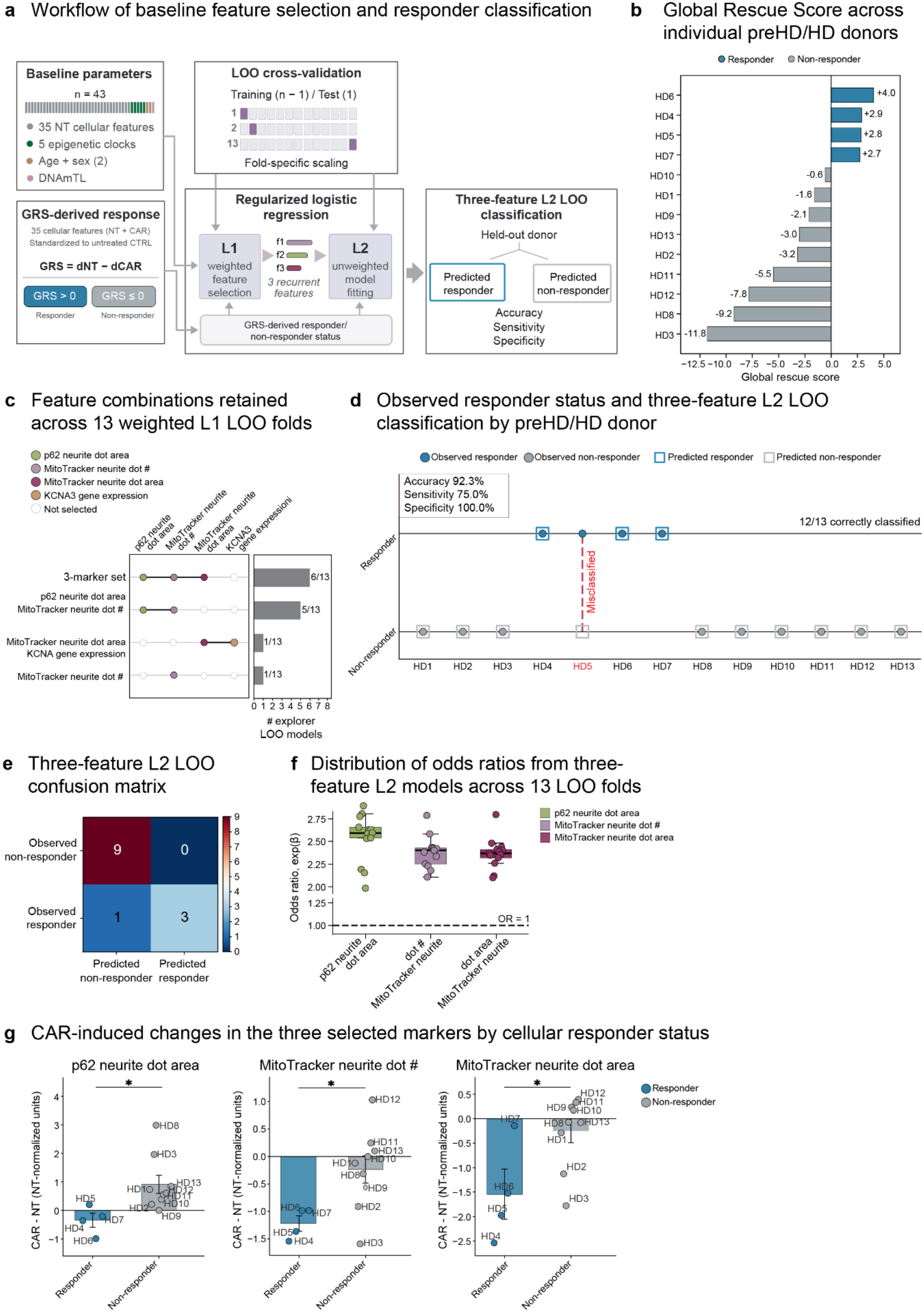
Donor-specific CAR response and leave-one-out classification in preHD- and HD-iNs. **(a)** Workflow for GRS-derived cellular responder labeling, the 43 baseline predictors (35 NT cellular variables, age, sex, five epigenetic age-acceleration measures, and one age-adjusted DNAmTL residual), class-weighted L1 feature selection across 13 leave-one-out (LOO) folds, and subsequent unweighted L2 classification using three fixed features in a separate LOO procedure. Predictor scaling was estimated from the 12 training donors within each fold. Because the final features were selected using aggregated information from all L1 folds, L2 evaluation was post-selection rather than fully nested. **(b)** Donor-level global rescue scores (GRS) calculated from the difference between NT and CAR Euclidean distances to the untreated CTRL centroid in the standardized 35-parameter phenotype space; positive values denote responder profiles and non-positive values non-responder profiles. **(c)** Predictor combinations retained by the weighted L1 models across the 13 LOO folds; filled circles indicate retention, open circles non-retention, and horizontal bars fold frequency. **(d)** GRS-derived observed responder status and held-out classifications from the three-feature L2 model for each preHD or HD donor. **(e)** Confusion matrix for the L2 held-out LOO classifications. **(f)** Fold-specific odds ratios [exp(β)] calculated from standardized L2 coefficients for p62 neurite dot area, MitoTracker neurite dot number, and MitoTracker neurite dot area; the dashed reference line indicates OR = 1. **(g)** CAR − NT changes in the three selected imaging features grouped by GRS-derived responder status; each point represents one donor. Between-group comparisons used exact two-sided Mann-Whitney U tests, with nominal uncorrected significance marked as \**p* < 0.05.

Treatment outcome differed markedly among donors. HD6, HD4, HD5, and HD7 showed positive global rescue scores and were therefore classified as cellular responders, whereas the remaining donors showed negative scores of varying magnitude. Thus, although CAR produced favourable group-level effects on neuronal morphology and mitochondrial parameters, these effects did not translate into uniform multivariate rescue across all preHD and HD donors. Instead, the magnitude and direction of the overall response were strongly donor-dependent.

To assess whether cumulative disease burden was associated with donor-specific cellular responses to CAR, linear regression analysis was performed using CAP and GRS. No significant association was observed (R² = 0.031, p = 0.566; Supplementary Fig. 7).

### Baseline iN features are associated with donor-specific CAR response

We first evaluated whether baseline characteristics were associated with GRS-derived cellular responder status using class-weighted L1-regularized logistic regression with 43 candidate baseline predictors in 13 leave-one-out (LOO) folds (Fig. 5a). The exploratory weighted L1 models correctly classified 11 of 13 held-out donors (84.6% accuracy; 75.0% sensitivity; 88.9% specificity), with HD3 and HD7 misclassified (Supplementary Fig. 6a). Selection frequencies across the 13 L1 training folds were highest for MitoTracker neurite dot number (12/13), p62 neurite dot area (11/13), and MitoTracker neurite dot area (7/13), whereas *KCNA3* expression was retained in one fold (Supplementary Fig. 6b). The corresponding feature combinations are summarized in Fig. 5c: all three selected imaging features were retained together in six folds, while MitoTracker neurite dot number and p62 neurite dot area were retained together in five additional folds. The three most frequently retained baseline imaging features were subsequently fixed in an unweighted L2-regularized logistic-regression model and evaluated using a separate 13-fold LOO procedure (Fig. 5a). This three-feature L2 classifier correctly classified 12 of 13 donors (92.3% accuracy; 75.0% sensitivity; 100.0% specificity; Fig. 5d), with HD5 the only misclassified donor. The confusion matrix comprised nine true negatives, zero false positives, one false negative, and three true positives (Fig. 5e). Across the 13 LOO folds, odds ratios estimated from the standardized L2 coefficients remained above one for all three predictors, although their magnitudes varied between folds suggesting positive relation of these features with response (Fig. 5f). CAR-induced changes in the three selected imaging features showed nominally significant differences between GRS-defined responder and non-responder donors (Fig. 5g). These comparisons are descriptive rather than independent validation, as changes in these same measurements contribute to the GRS used to define the groups. CAP was not significantly associated with CAR-induced changes in any of the three selected neuritic features (all *p* > 0.05). These within-cohort findings are exploratory: because the three L2 predictors were selected using aggregate L1 information from all 13 donors, the L2 LOO accuracy is post-selection and does not provide an independent estimate of generalizability.

## DISCUSSION

In this study, we investigated CAR-associated cellular responses in directly reprogrammed iNs from CTRL, preHD, and manifest HD donors, with a particular focus on donor-specific variability within the gene positive HD group. CAR altered neuritic morphology, total *HTT* transcript levels, Kv1.2-associated measurements, and MitoTracker-associated phenotypes, with effects differing across donor groups. We then examined heterogeneity in the integrated cellular response among preHD and HD donors using the GRS. Finally, exploratory baseline-feature classification identified untreated neuronal phenotypes associated with the direction of GRS-defined cellular response within this cohort.

Direct neuronal conversion is particularly suited to addressing this question because it can retain some donor-associated and age-related features that may influence neurodegenerative phenotypes and pharmacological responsiveness [33,34,38–40]. Considerable inter-donor heterogeneity was evident across neuronal morphology, mitochondrial measurements, Kv1.2 intensity, autophagy-lysosomal markers, and epigenetic parameters. Rather than treating this variability simply as experimental noise, our results indicate that it contains biologically relevant information. Indeed, *HTT* expression, mitochondrial measurements, and Kv1.2-related parameters were among the strongest contributors to inter-donor variation in the integrated phenotypic analysis, while several cellular parameters showed nominal associations with age, CAG repeat length, and epigenetic age estimates.

Although direct conversion can retain some donor-age-associated characteristics, the resulting cultures should not be treated as equivalent to mature human brain neurons. Retention of age-related signatures, neuronal subtype composition, and functional maturation are separate properties that require distinct validation.

CAR produced coordinated increases in several neurite-associated parameters in manifest HD-iNs, including neurite length, number, area, and width. These findings are consistent with previous evidence that CAR can modulate neuronal excitability and network activity [31,32]. CAR-associated changes were observed more consistently in manifest HD neurons than in preHD-iNs; however, the present analyses were not designed to test a group-by-treatment interaction. Given the limited number of preHD donors, this comparison is exploratory and cannot distinguish disease stage from differences in donor age, individual background, or maturation state. Disease-stage-specific effects will require confirmation in a larger, appropriately matched cohort.

Importantly, baseline neurite measurements were not significantly reduced in the manifest HD group relative to controls. The increases observed after CAR exposure therefore document neuritic remodelling, rather than demonstrated correction of an established morphological deficit. The available imaging endpoints cannot establish whether this structural response was functionally adaptive or stress associated.

The interpretation of these effects should also take the experimental exposure into account. The single 1 µM CAR condition was selected from the donor-derived fibroblast viability screen and was intended as an exploratory phenotypic-screening condition, rather than to define neuronal potency, receptor selectivity, or clinically relevant brain exposure. CAR has preferential D3/D2 receptor pharmacology in the nanomolar range and documented *in vivo* D3/D2 target engagement [26,55–57]; therefore, effects observed at 1 µM may additionally reflect noncanonical mechanisms. Moreover, only parent CAR was tested, whereas its active metabolites contribute to the clinically relevant active moiety [58]. D3 receptor expression in the adult human brain is regionally, and cell-type restricted rather than uniformly neuronal [18,56]. Consistent with this, exploratory RT-qPCR measurements yielded high *DRD3* Ct values that precluded reliable quantification in the same pan-neuronal iN cultures, whereas *DRD1* and *DRD2* were quantifiable (Fig. 1e). Consequently, the present experiments cannot determine whether D3 receptor engagement contributed to the observed CAR-associated phenotypes or distinguish D2-mediated from other mechanisms.

A particularly interesting finding was the reduction of total *HTT* transcript levels following CAR treatment in manifest HD-iNs. *HTT* lowering has become a major therapeutic strategy in HD [59,60], although the present experiments were not designed to determine whether CAR acts directly on *HTT* transcription or through an indirect regulatory mechanism. Moreover, total rather than allele-specific *HTT* expression was measured, and therefore the relative contribution of mutant and wild-type *HTT* cannot be distinguished. Nevertheless, the absence of comparable transcriptional changes in *DRD1*, *DRD2*, *KCNA2*, and *KCNA3* suggests that the reduction in *HTT* may not reflect generalized transcriptional suppression, although broader transcriptomic analyses would be required to establish specificity.

Mitochondrial phenotypes were another prominent component of the CAR response. Mitochondrial dysfunction, altered dynamics, and impaired mitochondrial homeostasis are well-established components of HD pathophysiology [8–10,61]. Manifest HD-iNs showed elevated MitoTracker-associated measurements at baseline, particularly in neurites, while CAR reduced MitoTracker-positive area in both neuronal cell bodies and neurites. Although this shift was towards the CTRL reference, it should not by itself be interpreted as functional mitochondrial normalization. Because MitoTracker Deep Red signal can be influenced by mitochondrial membrane potential [62], these measurements alone cannot distinguish changes in mitochondrial mass, morphology, distribution, membrane potential, or clustering. Functional measurements of respiration, membrane potential, mitochondrial dynamics, and transport will therefore be required to establish the underlying mechanism. The contribution of two MitoTracker-related parameters to the response-classification profile further suggests that mitochondrial phenotypes are closely linked to donor-specific CAR response.

The Kv1.2 response further supports the context-dependent nature of CAR action. CAR reduced total neuritic Kv1.2 intensity in preHD-iNs but increased total Kv1.2 intensity in manifest HD neurons, while *KCNA2* transcript levels remained unchanged. This dissociation between gene expression and immunofluorescence intensity may reflect changes in Kv1.2 localization, trafficking, stability, or turnover, although changes in neurite morphology could also contribute to the observed total intensity differences. Given the central role of voltage-gated potassium channels in regulating neuronal excitability and membrane repolarization, changes in Kv1.2 distribution may have functional consequences. Supporting this possibility, our recent work demonstrated that CAR modulates intrinsic excitability and network dynamics of hippocampal neurons in a cell-type-dependent manner [32]. However, further functional studies will be required to directly link the Kv1.2 alterations observed here to changes in electrophysiological properties.

CAR had a more restricted effect on the autophagy-lysosomal system. Altered autophagy and impaired subcellular autophagic processes have previously been implicated in HD, including in HD-iNs [10,13,14,39,40,63]. The selective increase in neuritic p62-positive dot number in manifest HD-iNs indicates that treatment modifies a specific subcellular component of this pathway, whereas LC3 and LAMP1 measurements remained largely unchanged. Importantly, an increase in p62-positive dot number cannot distinguish enhanced cargo recruitment from impaired autophagic degradation, and therefore these data should not be interpreted as evidence for increased or decreased autophagic flux. Notably, although CAR increased neuritic p62 dot number at the group level, p62 neurite dot area emerged as one of the three parameters contributing to the response-classification profile. Dopamine D2/D3 receptor signalling has been implicated in the regulation of intracellular pathways involved in neuronal excitability and autophagy [64,65]. These mechanisms may contribute to the cellular effects observed following CAR treatment, although their involvement remains to be established.

The separate clinical registry analysis provides context for investigating CAR in HD, rather than a clinical validation of the cellular response profiles. Previous reports of symptomatic improvement during CAR treatment came from a small, selected HD cohort [28,29], in contrast the separate NEAK registry analysis in the present study documented diverse clinical histories and hospitalization patterns around first recorded CAR dispensing. However, these observational records cannot establish causality, particularly as registry patients were not linked to the cell culture donors. The heterogeneity observed independently in the clinical registry and patient-derived neuronal models highlights the importance of investigating individual variability in drug response. Consequently, these data underscore the importance of patient stratification in efficacy and health-economic evaluations, providing a rationale for investigating individual CAR-associated cellular responses under controlled experimental conditions in with our approach.

At the cellular level, the integrated GRS showed that group-level changes did not translate into a uniform donor response. Across 35 phenotypic parameters, the magnitude and direction of CAR-associated shifts varied substantially between individual preHD and HD donors. Thus, donor-level analysis revealed response patterns that were not apparent from group averages alone. While CAP was not significantly associated with GRS in the present cohort (Supplementary Fig. 7), the relationship between cumulative disease burden and cellular responsiveness to CAR requires further investigation in a larger donor cohort.

This donor-specific variability raised the question of whether the direction of GRS-defined cellular response could be anticipated from untreated neuronal features. The exploratory classifier combined p62 neurite dot area with MitoTracker neurite dot number and area, integrating autophagy-related and mitochondria-associated imaging measurements. Although 12 of 13 GRS-defined response labels were correctly classified in post-selection, within-cohort LOO-CV, independent donor cohorts are required to assess generalizability.

From a translational, patient-derived iNs may offer a cellular phenotypic readout of donor-specific responses to CAR, complementary to conventional genetic and clinical markers. However, the present findings do not establish that the *in vitro* response predicts clinical benefit; this would require prospective validation in an independent cohort with matched cellular and clinical data.

Overall, this study characterizes the cellular effects of CAR in HD-iNs, demonstrates substantial donor-specific heterogeneity in the direction and magnitude of multivariate phenotypic shifts, and identifies baseline neuronal features associated with GRS-defined response patterns in an exploratory within-cohort analysis. These findings support directly reprogrammed patient-derived neurons as a platform for investigating individual variability in cellular drug responses in HD, while the clinical relevance of these response profiles remains to be established.

## DATA AND CODE AVAILABILITY

The processed donor-level data matrices (35 imaging/gene-expression parameters x 23 donors x 2 treatment conditions; donor metadata including age, CAG repeat length, and epigenetic clock estimates) and the code used for data normalization, statistical analysis, and figure generation are available in the following GitHub repository: https://github.com/annaanoirabbas/CAR-HD-analysis. DNA methylation array data will be deposited in the Gene Expression Omnibus (GEO) and made publicly available upon publication.

Processed data and analysis code supporting the real-world clinical analysis are available upon reasonable request. Access to the anonymized raw healthcare records is available per request for research purposes within the secure research environment of the Health Services Management Training Centre at Semmelweis University, subject to the applicable data access and security regulations.

## ACKNOWLEDGEMENT

We thank colleagues at Gedeon Richter Plc. and all members of the HCEMM-SU Neurobiology and Neurodegenerative Diseases Research Group for their valuable comments, discussions, and support during the preparation of this work. We thank Tibor Pankotai for his scientific guidance and continued support throughout the study. We also acknowledge the Semmelweis University Viral Vector Core Facility for their contribution to lentiviral vector production. Lajos Kemény and Zoltán L. Veréb are thanked for providing fibroblast biopsy material used in this work.

## FUNDING

This study was supported by the Gedeon Richter Research Grant (TP17-2023-006), the Hungarian National Research, Development and Innovation Fund (TKP-NVA-20, FK_23_146912), HUN-REN (TKCS-2024/37), and the European Union’s Horizon 2020 programme (739593). Additional support from the Hungarian National Research, Development and Innovation Fund was provided to A.A.A. and B.K. (2023-2.1.2-KDP-2023-00016), S.T. (OTKA FK_142508), D.K. (EKOP-26-3-II-ELTE-20260319), I.J.J. and J.M.M. (GENOMIT, 2024-1.2.2-ERA_NET-2024-00010), A.B., I.F., C.K., S.K. and E.Z. (2026-4.1.1-MISSZIÓK-2026-00011), and C.K. (146113). S.T. was additionally supported by the Excellence Fund of Eötvös Loránd University (EKA_2022/045-P302-1), J.M.M. by the HUN-REN Multiomics Neurodegeneration Research Group (0207107), and C.K. by the János Bolyai Research Scholarship of the Hungarian Academy of Sciences.

## ETHICAL STATEMENT

The study was performed in accordance with the Declaration of Helsinki and applicable institutional and regulatory requirements. Written informed consent was obtained from all participants before collection of fibroblast samples. Human dermal fibroblasts were obtained from the HCEMM-USZ Skin Research Group (Hungary; Biobank ID: 001335998), the Cambridge Brain Bank (Cambridge, UK), and the Institute of Genomic Medicine and Rare Disorders. Samples were used under ethical approvals IV/2625-1/2021/EKU, REC 09/H0311/88, and 44599-2/2013/EKU, with the use of fibroblast lines covered by the latter approval in the neuronal conversion study additionally authorized through amendment IV/1029-1/2022/EKU. The use of the Hungarian National Health Insurance Fund (NEAK) database was approved under “Examining the impact of COVID and other diseases of major public health importance on healthcare delivery practices and health outcomes, based on administrative data” Case number: BM/14830-3/2024, duration of the study: 01 July 2024 – 31 July 2027, issued Budapest, 19 July 2024.

## CONFLICTS OF INTEREST

Gedeon Richter Plc. was consulted regarding interpretation of the study results and potential directions for subsequent research. The authors declare no competing interests.

## AUTHOR CONTRIBUTIONS

A.A.A. designed the experimental plan, carried out the cell-based experiments, performed the analyses and statistical evaluation, prepared the figures, and wrote the initial draft of the manuscript under the supervision of K.P. S.K. calculated the robust clock predictions and age acceleration under the supervision of C.K. I.F. and I.J.J. performed the analysis and interpretation of the clinical data, with J.M.M. contributing to their clinical interpretation. E.Z.-P. developed and performed the predictive modelling and response-classification analyses. I.J.J, J.M.M, and T.L.H provided insights and guidance on the application of CAR on cell lines. D.K. acquired the representative high-resolution fluorescence microscopy images under the supervision of S.T. M.E.G. contributed to the cell-based experimental work. B.K. validated the imaging data. A.G., R.A.B., and J.M.M. provided the fibroblast lines used in the study. K.P. conceived the study, supervised the project, and oversaw the overall direction and planning. J.G. analysed the DNA methylation data. All authors reviewed the manuscript, provided critical feedback, and contributed to refining the research and the manuscript.

## SUPPLEMENTARY MATERIAL

### Supplementary Tables

**Supplementary Table 1.** Epigenetic age acceleration and age-adjusted DNAmTL residuals in the study cohort.

| **Donor** | **Robust Hannum** | **Robust Pheno Age** | **Robust Horvath1** | **Robust Horvath2** | **Robust Grim Age** | **Robust DNAmTL** |
|---|---|---|---|---|---|---|
| C1 | -2.88 | -4.42 | -4.34 | -0.66 | 0.65 | -0.08 |
| C2 | 5.75 | 15.71 | 8.39 | 9.08 | 6.47 | -0.23 |
| C3 | 2.88 | 8.1 | 2.29 | 1.84 | 0.84 | 0.12 |
| C4 | -1.74 | -2.15 | -2.58 | 0.24 | -3.0 | 0.11 |
| C5 | 5.6 | 12.31 | 4.45 | 1.65 | -2.96 | -0.17 |
| C6 | 11.47 | 9.41 | 12.81 | 12.4 | -0.96 | -0.17 |
| C7 | -0.83 | -0.31 | 2.19 | 2.16 | 1.37 | 0.1 |
| C8 | -4.48 | 0.19 | -5.5 | -9.35 | 2.63 | -0.02 |
| C9 | -0.89 | -0.44 | -3.67 | -1.61 | 1.23 | -0.0 |
| C10 | -1.71 | -0.92 | -2.31 | -2.58 | -0.7 | -0.04 |
| HD1 | -2.53 | -4.56 | -2.07 | -2.91 | -2.53 | 0.08 |
| HD2 | -7.41 | -9.16 | -10.43 | -11.73 | 1.76 | 0.12 |
| HD3 | 2.89 | -3.2 | -1.73 | 4.14 | -3.79 | -0.02 |
| HD4 | -6.23 | -6.71 | -10.55 | -9.88 | -1.19 | 0.16 |
| HD5 | -9.31 | -14.05 | -10.97 | -14.18 | -1.41 | 0.05 |
| HD6 | -1.28 | -6.13 | 6.21 | 1.04 | -2.07 | 0.04 |
| HD7 | 4.94 | 5.04 | 9.2 | 3.31 | 4.15 | -0.14 |
| HD8 | 5.12 | 3.79 | 10.69 | 10.06 | 0.94 | 0.01 |
| HD9 | 0.7 | 1.22 | -0.42 | 4.08 | -0.01 | 0.01 |
| HD10 | 0.98 | 3.97 | -1.3 | -3.86 | 0.9 | 0.01 |
| HD11 | 2.51 | 1.72 | 3.91 | 6.85 | 0.49 | -0.07 |
| HD12 | -1.34 | -5.52 | 2.24 | 2.35 | 0.11 | 0.1 |
| HD13 | -2.2 | -3.89 | -6.5 | -2.43 | -2.91 | 0.04 |

**Supplementary Table 2.** Donor-level principal component scores (PC1–PC5) from PCA of 35 untreated baseline phenotypic parameters across all 23 donors.

| **Donor** | **Group** | **PC1** | **PC2** | **PC3** | **PC4** | **PC5** |
|---|---|---|---|---|---|---|
| C1 | CTRL | 0.9467 | -1.4111 | 0.3866 | -1.4949 | -1.5146 |
| C2 | CTRL | 1.4060 | -1.3561 | -2.9422 | 0.9463 | -2.2022 |
| C3 | CTRL | 1.3508 | -0.7556 | 0.5965 | 0.1701 | -1.0028 |
| C4 | CTRL | 0.6028 | -2.4428 | 2.5975 | 0.3155 | -2.6314 |
| C5 | CTRL | 5.6502 | 0.5154 | -0.7003 | -1.7158 | 1.1049 |
| C6 | CTRL | -1.4892 | -1.8090 | -2.2949 | 2.0285 | 0.0336 |
| C7 | CTRL | -0.8081 | -0.0084 | 5.7256 | 2.6593 | -0.6458 |
| C8 | CTRL | 0.0182 | -0.6755 | -0.5475 | -0.3789 | -0.8148 |
| C9 | CTRL | 2.8007 | -0.7476 | -0.1562 | -0.0128 | -0.5504 |
| C10 | CTRL | 0.1226 | 0.0639 | -2.4030 | 0.0284 | 0.2315 |
| HD1 | preHD | 1.9758 | -0.8499 | 3.5229 | -2.8943 | 0.2355 |
| HD2 | HD | -1.4034 | -0.8694 | -3.1818 | 2.3222 | -0.3382 |
| HD3 | HD | 2.7710 | 3.7694 | -1.0770 | -1.7955 | 0.6046 |
| HD4 | HD | -2.8432 | 8.1799 | 1.2842 | 1.5847 | 0.4678 |
| HD5 | HD | -0.0974 | 3.4636 | 0.1463 | -0.0220 | -0.0181 |
| HD6 | HD | 0.1120 | -0.4754 | 0.0266 | 4.1294 | 3.2996 |
| HD7 | preHD | -0.6290 | -3.0535 | 1.5007 | 0.3154 | 5.7879 |
| HD8 | HD | -0.0733 | 1.2963 | 0.0088 | -1.8970 | -2.1165 |
| HD9 | preHD | 1.1684 | -1.5015 | -0.5602 | -2.0586 | 1.5436 |
| HD10 | HD | 2.0490 | 0.8546 | -2.6039 | 2.0584 | -0.3987 |
| HD11 | HD | -2.5177 | 0.5851 | -0.3028 | -3.8802 | 1.6445 |
| HD12 | HD | -9.9663 | -1.4009 | -1.1131 | -2.3326 | -0.4703 |
| HD13 | HD | -1.1466 | -1.3716 | 2.0869 | 1.9245 | -2.2496 |

**Supplementary Table 3.** Principal component loadings (PC1–PC5) of the 35 untreated baseline phenotypic parameters.

| **Parameter** | **PC1** | **PC2** | **PC3** | **PC4** | **PC5** |
|---|---|---|---|---|---|
| *DRD1* expression | 0.0823 | -0.0271 | -0.0479 | -0.0264 | 0.0118 |
| *DRD2* expression | -0.0541 | -0.0415 | 0.2819 | -0.0239 | 0.2997 |
| *HTT* expression | -0.1184 | 0.2483 | -0.0310 | -0.0443 | -0.0359 |
| *KCNA2* expression | -0.0129 | 0.0548 | 0.2268 | -0.0078 | 0.1141 |
| *KCNA3* expression | -0.1180 | 0.2147 | 0.1266 | 0.1226 | -0.0057 |
| Kv1.2 protein: Cell body average intensity | -0.2211 | -0.2052 | -0.1130 | -0.2442 | 0.0627 |
| Kv1.2 protein: Cell body total intensity | -0.1743 | -0.2645 | -0.1186 | -0.1622 | 0.0560 |
| Kv1.2 protein: Neurite average intensity | -0.2538 | -0.1921 | -0.0385 | -0.1918 | 0.0203 |
| Kv1.2 protein: Neurite total intensity | -0.2449 | -0.1774 | -0.0388 | -0.2000 | 0.0821 |
| LAMP1: Cell body spot area | 0.1970 | -0.2072 | 0.0946 | -0.1881 | -0.0946 |
| LAMP1: Cell body spot count | 0.2253 | -0.1510 | 0.0830 | -0.1858 | -0.1030 |
| LAMP1: Neurite spot area | 0.1144 | -0.1901 | 0.3084 | -0.0068 | -0.0860 |
| LAMP1: Neurite spot count | 0.1400 | -0.1767 | 0.2725 | -0.0640 | -0.0746 |
| LC3: Cell body spot area | 0.0498 | 0.0256 | 0.0776 | -0.2548 | 0.2163 |
| LC3: Cell body spot count | -0.0467 | 0.2469 | 0.1622 | -0.2555 | 0.1335 |
| LC3: Neurite spot area | 0.0960 | 0.0044 | 0.2695 | -0.2972 | 0.2135 |
| LC3: Neurite spot count | 0.0670 | 0.0649 | 0.2904 | -0.2718 | 0.1443 |
| MitoTracker: Cell body spot area | 0.2824 | 0.0091 | 0.1459 | 0.0404 | 0.0658 |
| MitoTracker: Cell body spot average intensity | 0.2493 | 0.0603 | 0.1863 | 0.1535 | -0.0197 |
| MitoTracker: Cell body spot count | -0.2550 | 0.0751 | -0.0238 | -0.2315 | 0.1724 |
| MitoTracker: Cell body spot total intensity | 0.2909 | -0.0066 | 0.1414 | 0.0300 | 0.0515 |
| MitoTracker: Neurite spot area | -0.0861 | 0.2980 | -0.0639 | 0.0172 | 0.1883 |
| MitoTracker: Neurite spot average intensity | -0.1406 | 0.1763 | 0.1420 | -0.0180 | 0.0584 |
| MitoTracker: Neurite spot count | -0.0772 | 0.2738 | 0.0006 | 0.0505 | 0.2330 |
| MitoTracker: Neurite spot total intensity | -0.0137 | 0.3274 | 0.1034 | 0.1199 | 0.1379 |
| Morphology: Branches | -0.2255 | -0.0793 | 0.2342 | 0.0857 | -0.2201 |
| Morphology: Cell body area | -0.0354 | -0.0247 | 0.0108 | -0.2234 | 0.0292 |
| Morphology: Neurite area | -0.2409 | -0.0163 | 0.2768 | 0.1462 | -0.1337 |
| Morphology: Neurite count | -0.2255 | -0.0573 | 0.3028 | 0.0888 | -0.1138 |
| Morphology: Neurite length | -0.2313 | -0.0105 | 0.2776 | 0.1454 | -0.1792 |
| Morphology: Neurite width | -0.2701 | -0.0364 | 0.1796 | 0.0411 | -0.1707 |
| p62: Cell body spot area | -0.0247 | -0.2518 | 0.0308 | 0.2862 | 0.2689 |
| p62: Cell body spot count | -0.0508 | -0.2148 | 0.0129 | 0.3188 | 0.2847 |
| p62: Neurite spot area | -0.0375 | -0.1801 | 0.0142 | 0.1820 | 0.3622 |
| p62: Neurite spot count | -0.0308 | -0.2051 | 0.0006 | 0.1708 | 0.3778 |

**Supplementary Table 4.**
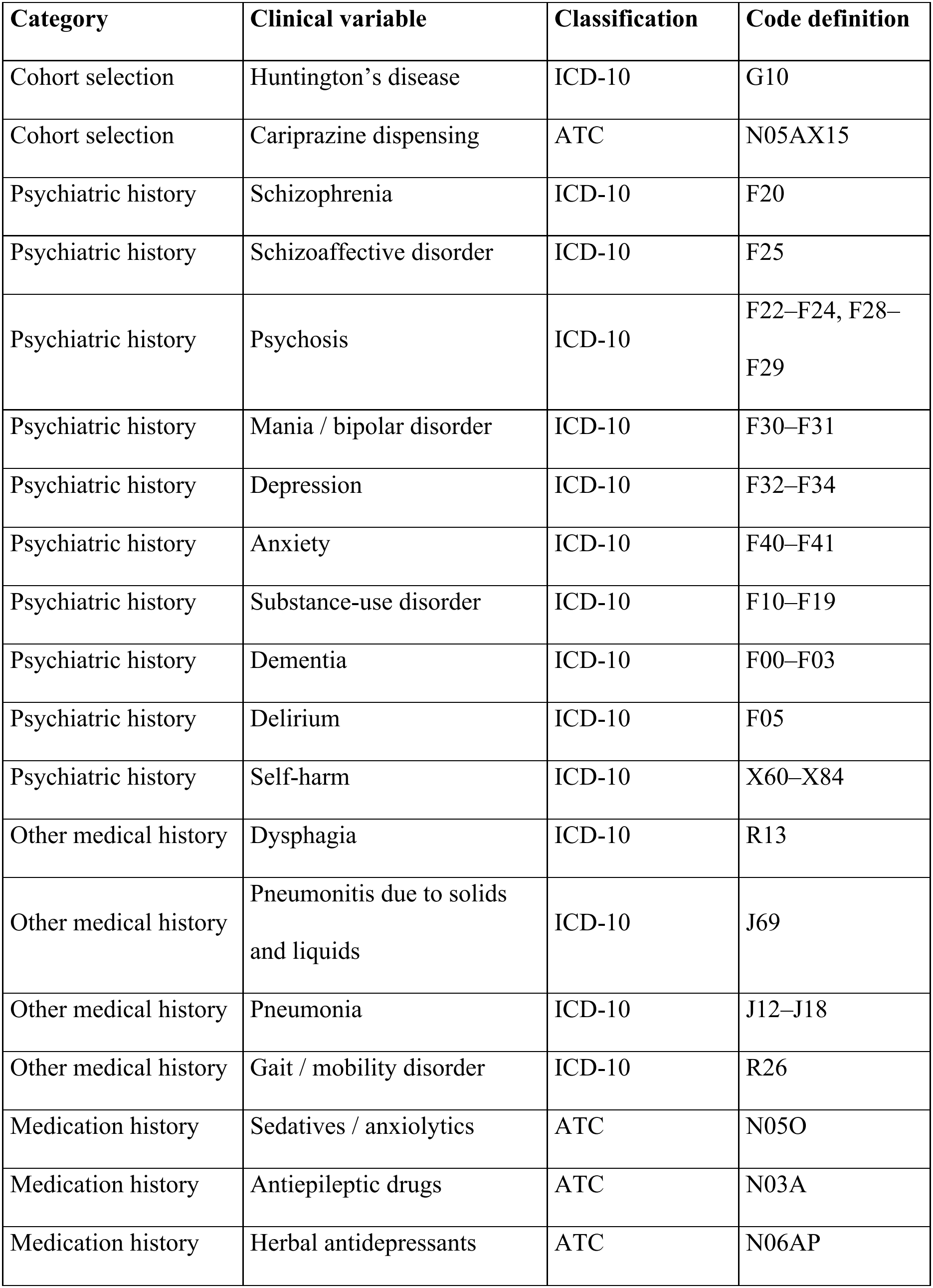
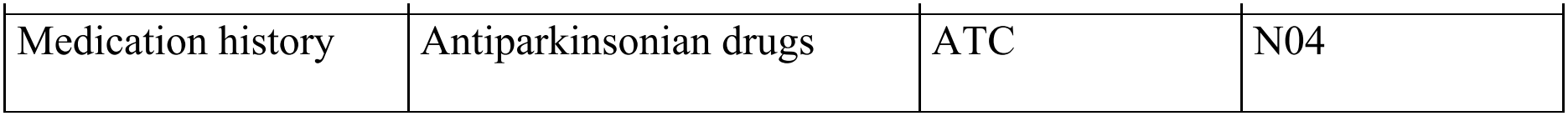
ICD-10 and ATC code definitions used for cohort selection and clinical history characterization.

### Supplementary Figures

**Supplementary Figure 1.**
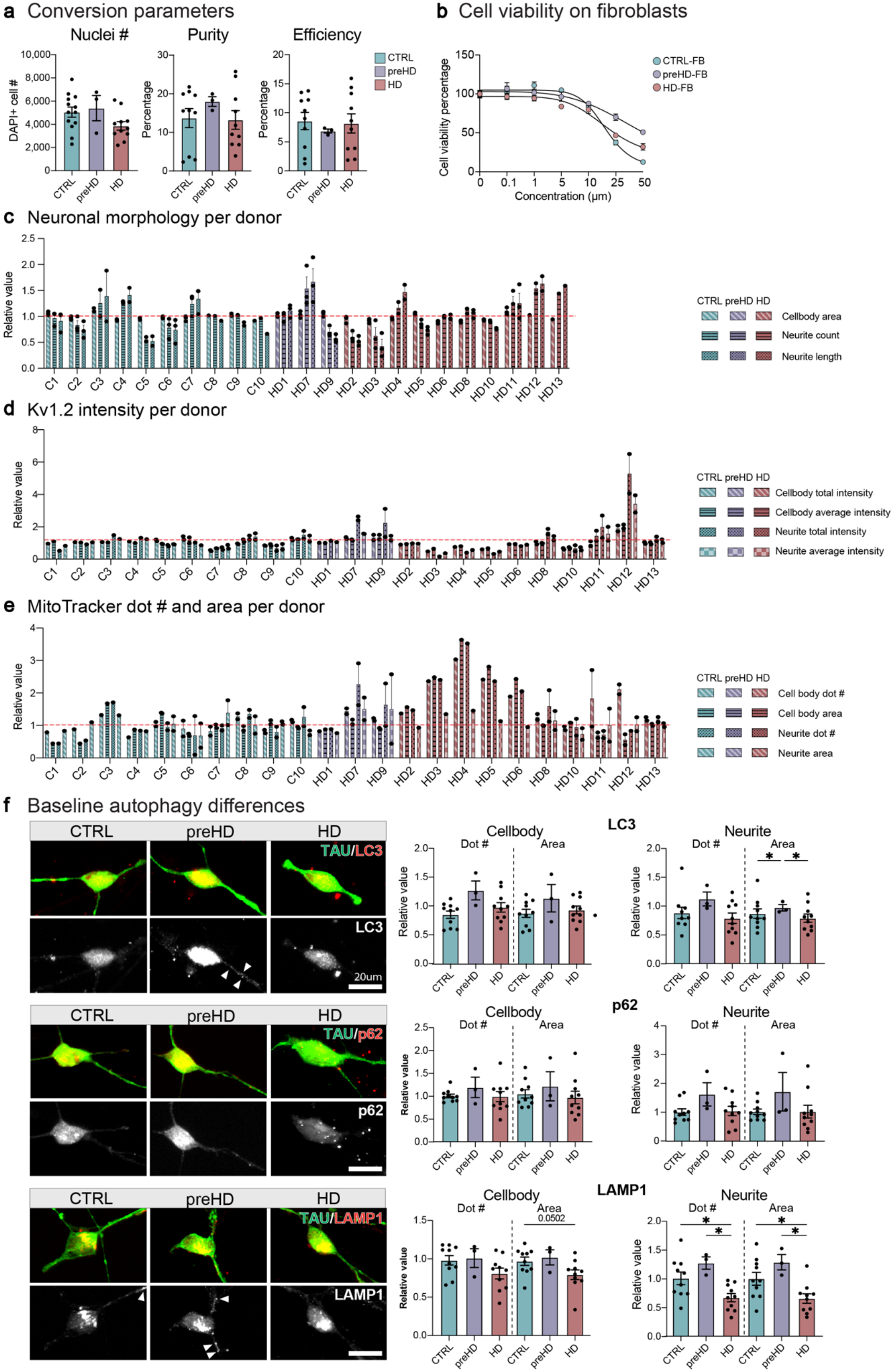
Quality control of iN conversion and donor-specific baseline phenotypes in CTRL-, preHD-, and HD-iNs. **(a)** DAPI-positive nuclei count, neuronal purity (TAU-positive cells divided by DAPI-positive nuclei), and conversion efficiency (TAU-positive cells divided by fibroblasts seeded) in CTRL-, preHD-, and HD-iNs. **(b)** CellTiter-Glo fibroblast viability measurements after 48-h exposure to the indicated CAR concentrations; values are normalized to vehicle controls. **(c)** Donor-level baseline cell-body area, neurite count, and neurite length. **(d)** Donor-level baseline Kv1.2 total and average fluorescence intensity in neuronal cell bodies and neurites. **(e)** Donor-level MitoTracker dot number and area in neuronal cell bodies and neurites. Values in (c–e) are expressed relative to the untreated CTRL-group mean (horizontal dashed reference line = 1). **(f)** Representative fluorescence images (scale bars: 20 µm) and quantification of LC3-, p62-, and LAMP1-positive dots and dot area in neuronal cell bodies and neurites (23 wells). Data in **(a)** and **(f)** are mean ± SEM; plotted points indicate donor samples (CTRL, *n* = 10; preHD, *n* = 3; HD, *n* = 10). Group comparisons were assessed using Tukey’s HSD post hoc test with family-wise error correction; \**p* < 0.05. White arrowheads in panel (f) highlight regions showing more pronounced differences in LC3- and LAMP1-positive staining.

**Supplementary Figure 2.**
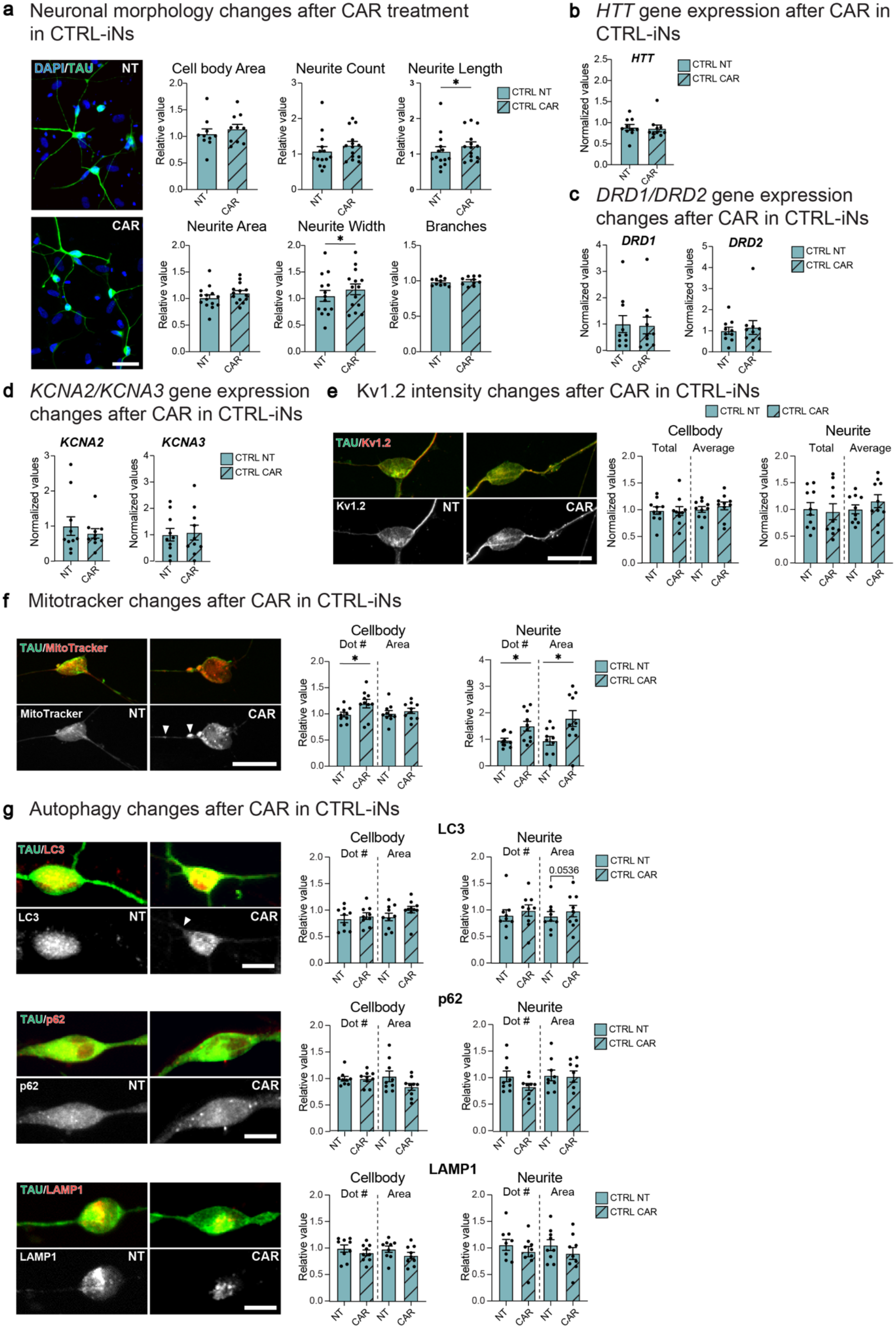
Effects of CAR treatment on CTRL-derived induced neurons. **(a)** Representative fluorescence images of NT and CAR-treated (1 µM, 48 h) CTRL-iNs (scale bar: 50 µm), with cell-body area, neurite count, length, area, width, and branch-point measurements. TAU-based morphology was assessed in three wells per donor and condition (30 wells per condition). **(b)** *HTT* expression. **(c)** *DRD1* and *DRD2* expression. **(d)** *KCNA2* and *KCNA3* expression. **(e)** Representative Kv1.2 images (scale bar: 20 µm) with quantification of total and average fluorescence intensity in cell bodies and neurites (15 wells per condition). **(f)** Representative MitoTracker images (scale bar: 20 µm) with dot-number and dot-area measurements in cell bodies and neurites (15 wells per condition). **(g)** Representative LC3-, p62-, and LAMP1-labelled images and corresponding dot-number and dot-area measurements (10 wells per condition for each marker; scale bars as indicated in the micrographs). Points represent individual CTRL donors (*n* = 10), and summaries show mean ± SEM. Normality of paired CAR − NT differences was assessed by Shapiro-Wilk testing; paired t-tests were used for normally distributed differences and Wilcoxon signed-rank tests otherwise. \**p* < 0.05. White arrowheads in panels (f) and (g) highlight regions showing more pronounced differences in MitoTracker and LC3 fluorescence.

**Supplementary Figure 3.**
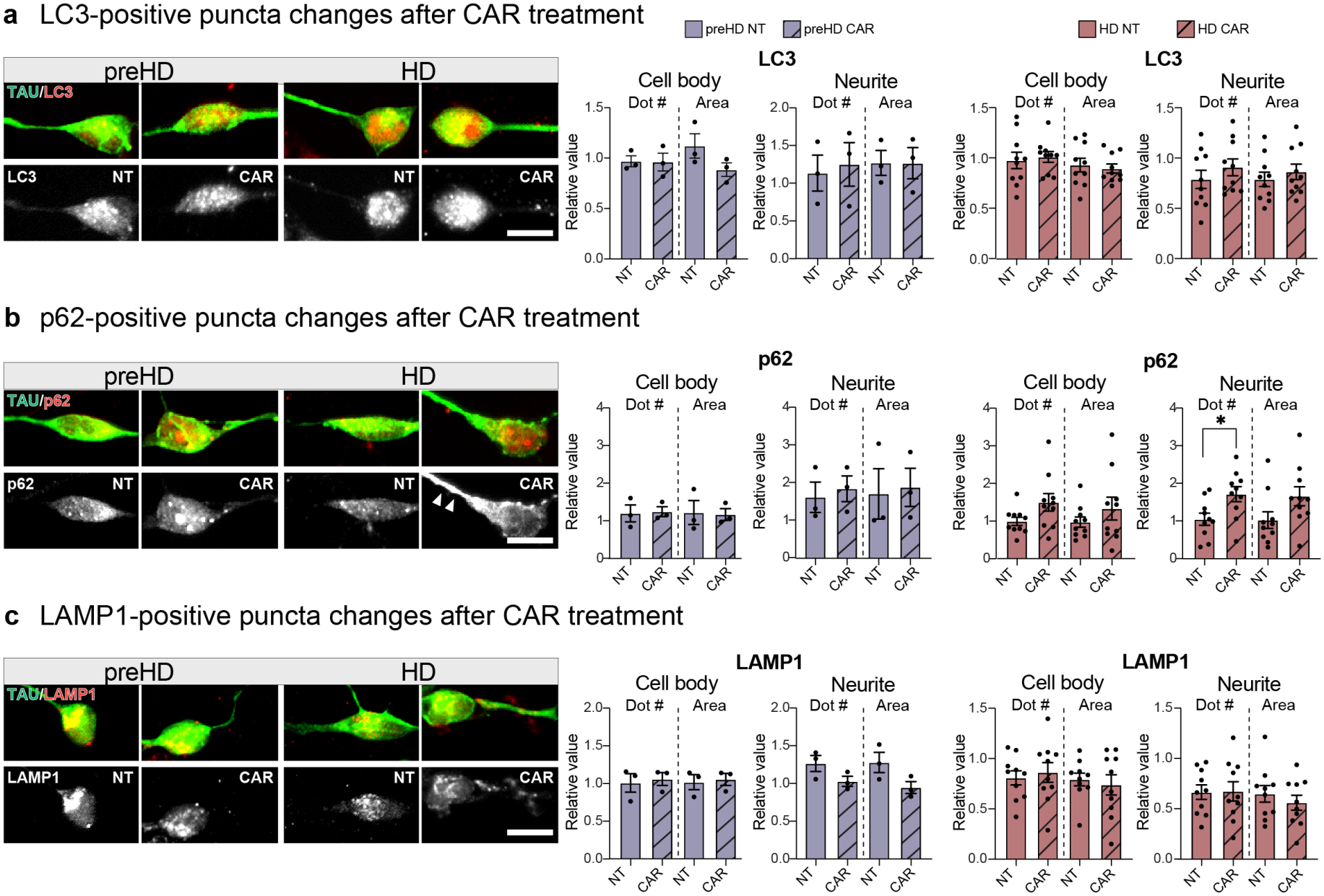
Effects of CAR treatment on autophagy-lysosomal markers in preHD- and HD-iNs. Representative images of LC3-, p62-, and LAMP1-positive structures in untreated (NT) and CAR-treated (1 µM, 48 h) preHD- and HD-iNs (scale bars: 10 µm), with quantification of dot number and dot area in cell bodies and neurites. Panels **(a)**, **(b)**, and **(c)** show LC3, p62, and LAMP1, respectively. For each marker, 13 wells per condition were analysed (three preHD and ten HD). Each plotted point represents a donor-derived sample (preHD, *n* = 3; HD, *n* = 10); data are mean ± SEM. Normality of paired CAR − NT differences was assessed using the Shapiro-Wilk test, followed by paired t-tests for normally distributed differences or Wilcoxon signed-rank tests otherwise; \**p* < 0.05. White arrowheads highlight regions showing more pronounced differences in p62-positive staining.

**Supplementary Figure 4.**
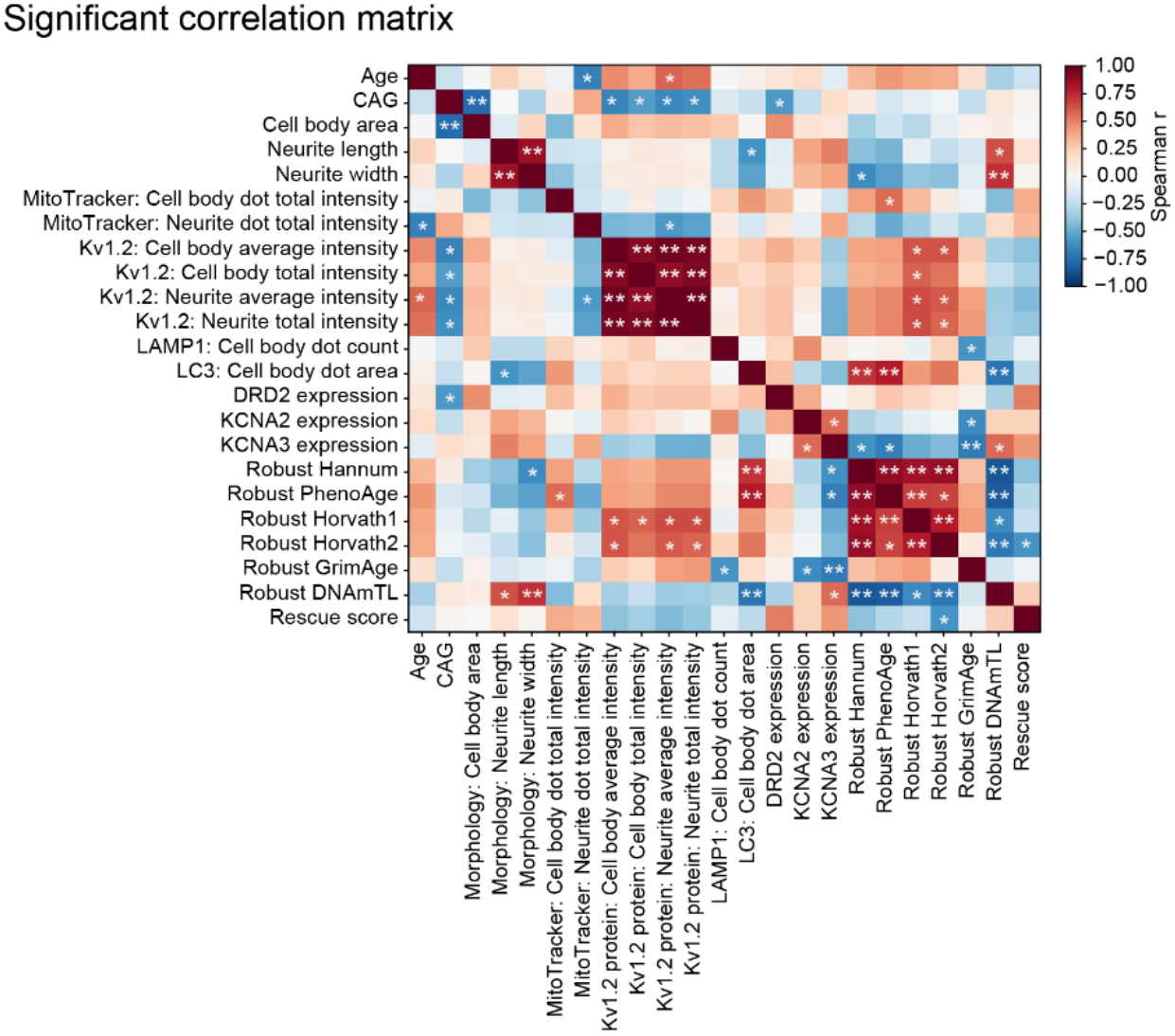
Exploratory baseline correlation matrix relating cellular phenotypes, donor covariates, epigenetic measures, and CAR response in preHD and HD donors. Exploratory Spearman correlation matrix of baseline cellular phenotypes, chronological age, CAG-repeat length, five epigenetic age-acceleration measures, the age-adjusted DNAmTL residual, and the GRS in the combined preHD and HD cohort (*n* = 13). Only variables with at least one nominally significant correlation to the indicated outcomes are displayed. Cell colour encodes Spearman’s rank correlation coefficient (ρ). Asterisks denote nominal, uncorrected p-values (\**p* < 0.05, \*\**p* < 0.01); no multiple-comparison adjustment was applied.

**Supplementary Figure 5.**
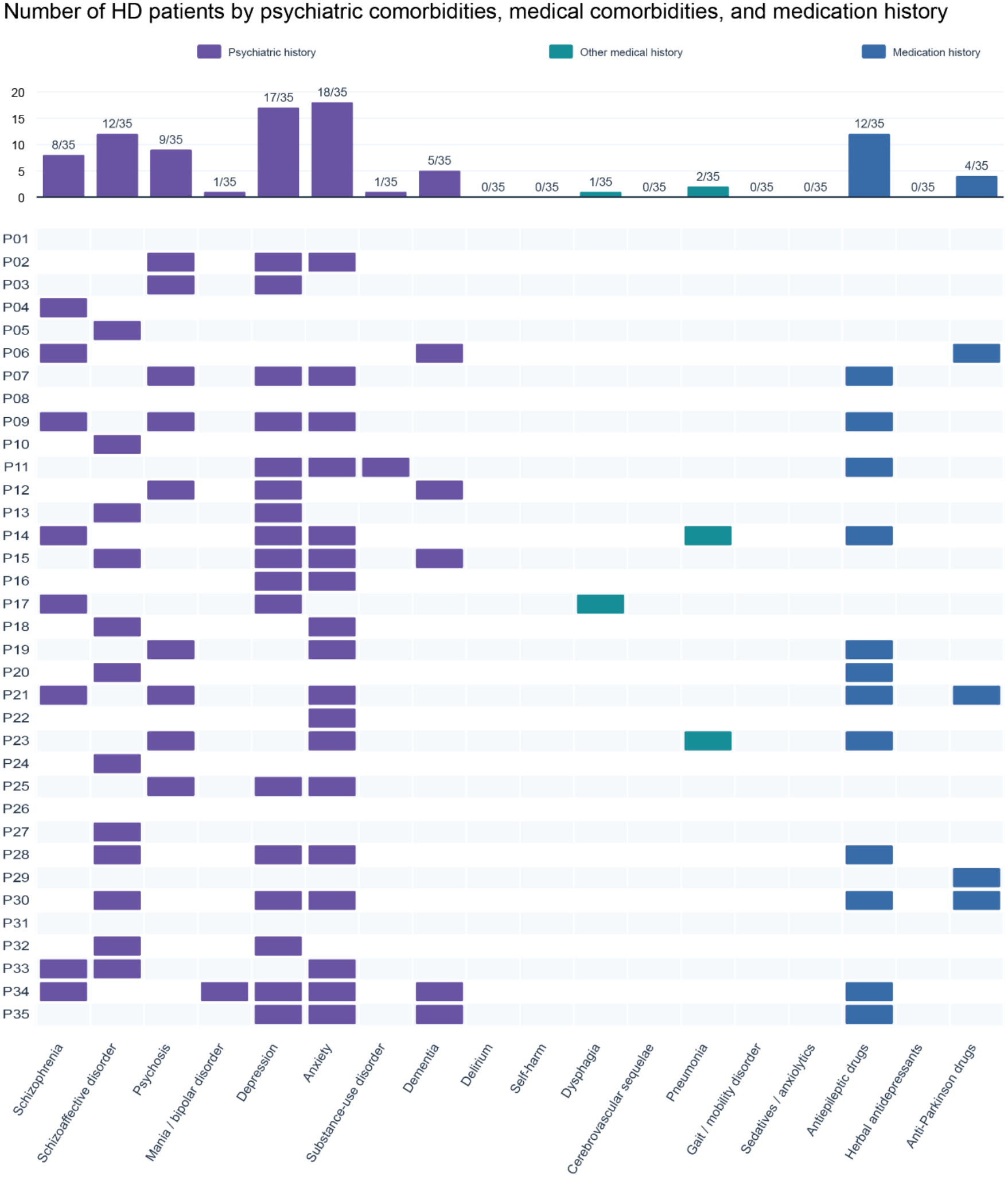
Clinical diagnoses and medication history in in patients with HD prior to first documented CAR dispensing. Overview of psychiatric diagnoses, other medical conditions, and medication history recorded in the Hungarian National Health Insurance Fund (NEAK) database for 35 patients with Huntington’s disease. The upper bar chart shows the number of patients with a record in each category, expressed as n/35. The lower matrix displays the distribution of these records across individual patients (P01–P35), with coloured cells indicating the presence of corresponding records. Purple denotes psychiatric history, teal denotes other medical history, and blue denotes medication history. Categories are not mutually exclusive, and individual patients may have records in multiple categories. ICD-10 and ATC code definitions are provided in Supplementary Table 4. The absence of a recorded entry does not necessarily indicate the absence of the corresponding clinical condition. Diagnostic and medication records reflect administrative coding and documented healthcare utilization rather than independently verified clinical diagnoses, symptom severity, or confirmed medication intake.

**Supplementary Figure 6.**
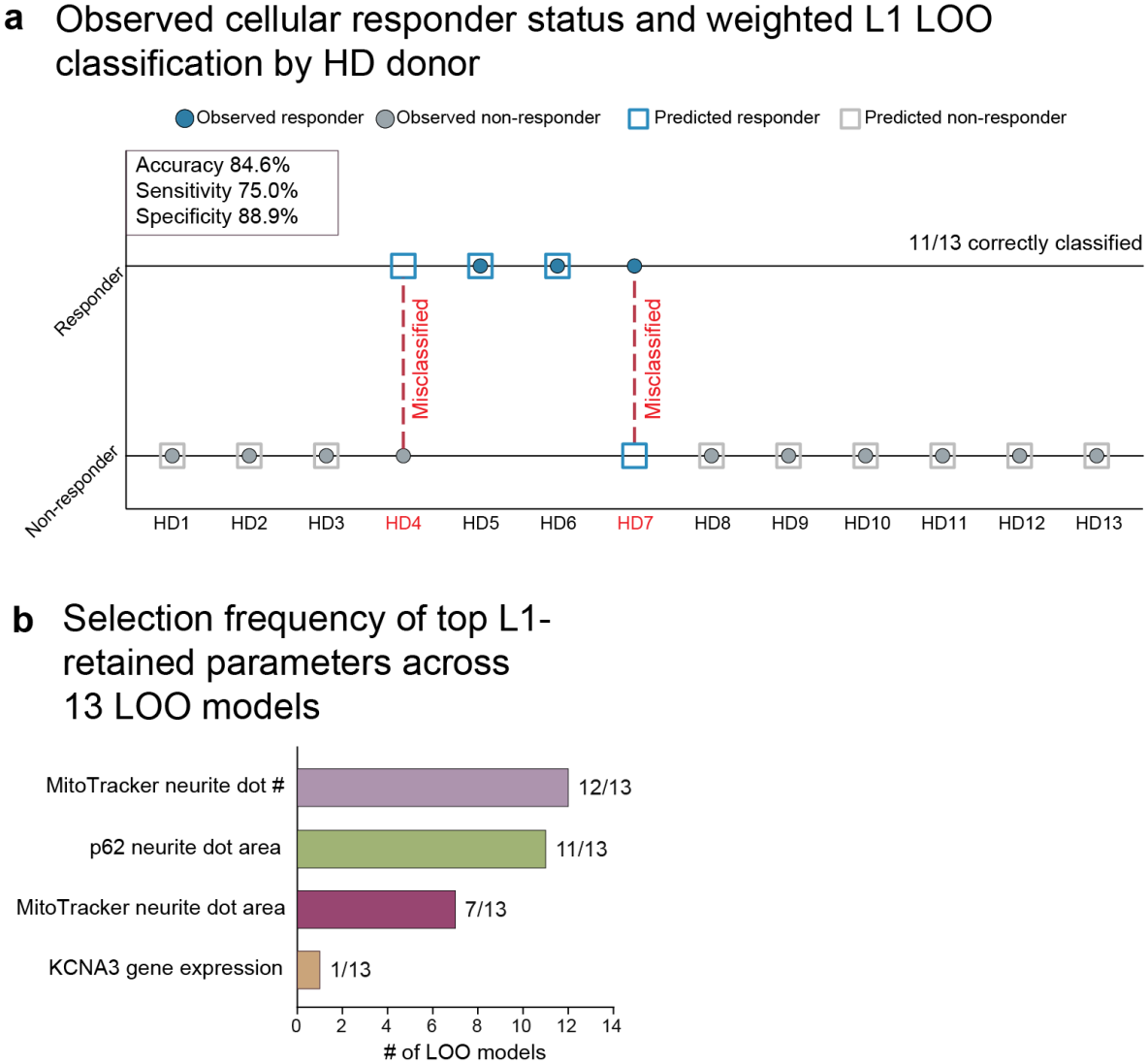
Weighted L1 logistic-regression classification and baseline feature-selection frequency in preHD and HD donors. **(a)** Donor-level observed GRS-derived responder status (filled circles) and held-out predictions (open squares) from weighted L1-regularized logistic regression fitted to 43 baseline candidate predictors in the 13-donor combined preHD/HD cohort. The LOO procedure comprised 12 training donors and one held-out donor per fold. Predictor scaling was fitted within each training fold; class weights were 0.3 for non-responders and 0.7 for responders. Red labels and dashed connectors mark discordance between observed and predicted classes. **(b)** Frequency of non-zero coefficients for individual baseline predictors across the 13 weighted L1 LOO training folds; bar labels indicate the number of folds retaining each feature.

**Supplementary Figure 7.**
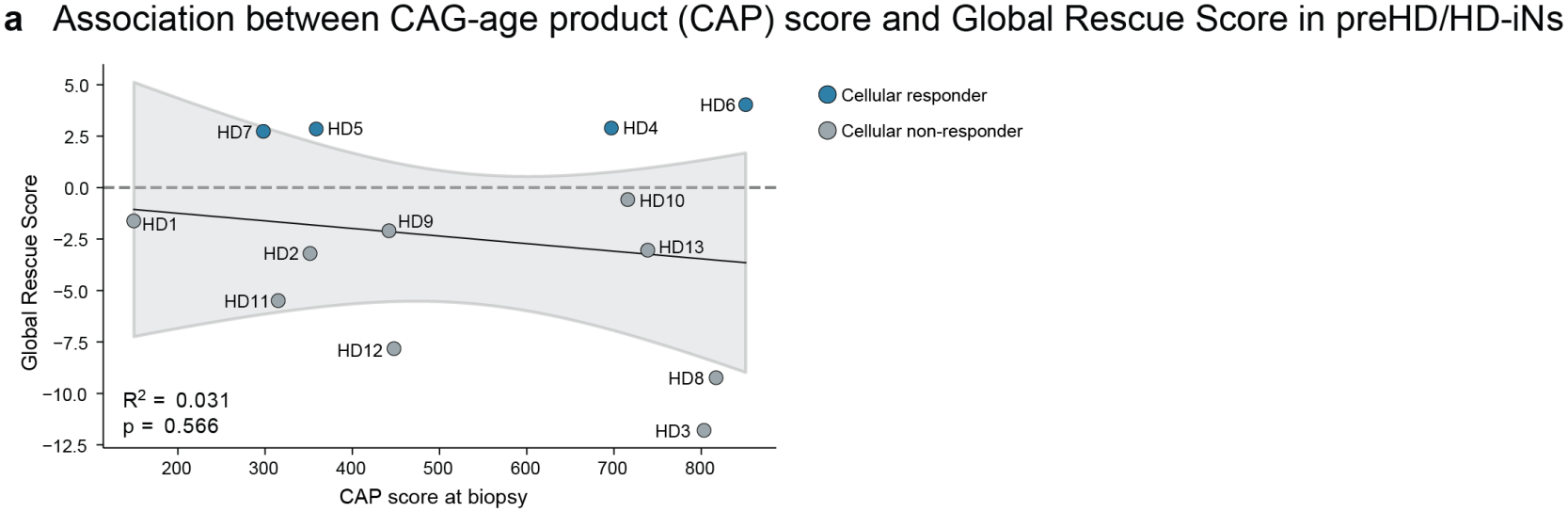
Association between CAG-age product (CAP) and Global Rescue Score (GRS) in preHD and HD donors. Linear regression analysis of the CAG-age product (CAP) score at biopsy and global rescue score (GRS) following CAR treatment (1 µM, 48 h). Each plotted point represents one donor (preHD, n = 3; HD, n = 10). Blue and grey circles indicate cellular responders and non-responders, respectively. The solid line represents the linear regression fit, with the shaded area indicating the 95% confidence interval. The horizontal dashed reference line indicates GRS = 0. The coefficient of determination (R²) and nominal two-sided p value are indicated in the panel.

## ABBREVIATIONS

ANOVA: analysis of variance
*ASCL1*: achaete-scute family bHLH transcription factor 1
*BRN2*: POU class 3 homeobox 2
CAG: cytosine-adenine-guanine trinucleotide repeat
CAP: CAG-age product
CAR: cariprazine
CpG: cytosine-phosphate-guanine
CTRL: control
DAPI: 4′,6-diamidino-2-phenylindole
DMEM: Dulbecco’s Modified Eagle Medium
DMSO: dimethyl sulfoxide
DNAm: DNA methylation
DNAmTL: DNA methylation-based telomere length
DPBS: Dulbecco’s phosphate-buffered saline
*DRD1*: dopamine receptor D1
*DRD2*: dopamine receptor D2
*DRD3*: dopamine receptor D3
ECM: early conversion medium
FBS: fetal bovine serum
GRS: global rescue score
HCA: high-content automated microscopy
HD: Huntington’s disease
HSD: honestly significant difference
*HTT*: huntingtin
ICC: immunocytochemistry
iN: induced neuron
iPSC: induced pluripotent stem cell
*KCNA2*: potassium voltage-gated channel subfamily A member 2
*KCNA3*: potassium voltage-gated channel subfamily A member 3
Kv1.2: potassium voltage-gated channel subfamily A member 2
Kv1.3: potassium voltage-gated channel subfamily A member 3
LAMP1: lysosomal-associated membrane protein 1
LC3: microtubule-associated protein 1A/1B-light chain 3
LCM: late conversion medium
LOO-CV: leave-one-out cross-validation
LV: lentiviral vector
MAE: mean absolute error
MAP2: microtubule-associated protein 2
MEF medium: mouse embryonic fibroblast medium
mHTT: mutant huntingtin
MOI: multiplicity of infection
NDIFF: neuronal differentiation medium
NEAK: Hungarian National Health Insurance Fund (Nemzeti Egészségbiztosítási Alapkezelő)
NT: untreated
p62: sequestosome 1 (SQSTM1)
PBS: phosphate-buffered saline
PCA: principal component analysis
PFA: paraformaldehyde
PGK: phosphoglycerate kinase promoter
preHD: premanifest Huntington’s disease
*REST*: RE1-silencing transcription factor
RRID: Research Resource Identifier
RT-qPCR: reverse-transcription quantitative real-time PCR
SD: standard deviation
SEM: standard error of the mean
shRNA: short-hairpin RNA
TAU: microtubule-associated protein tau
UHDRS: Unified Huntington’s Disease Rating Scale
WPRE: woodchuck hepatitis virus post-transcriptional regulatory element

## Notes

### Competing Interest Statement

The authors have declared no competing interest.

## REFERENCES

1. Tabrizi SJ, Flower MD, Ross CA, Wild EJ. Huntington disease: new insights into molecular pathogenesis and therapeutic opportunities. Nat Rev Neurol. 2020;16(10):529–546. 10.1038/s41582-020-0389-4

2. GeM-HD Consortium. CAG Repeat Not Polyglutamine Length Determines Timing of Huntington’s Disease Onset. Cell. 2019;178(4):887–900.e14. 10.1016/j.cell.2019.06.036

3. Jiang A, Handley RR, Lehnert K, Snell RG. From Pathogenesis to Therapeutics: A Review of 150 Years of Huntington’s Disease Research. Int J Mol Sci. 2023;24(16):13021. 10.3390/ijms241613021

4. Bates GP, Dorsey R, Gusella JF, et al. Huntington disease. Nat Rev Dis Primers. 2015;1:15005. 10.1038/nrdp.2015.5

5. Vonsattel JP, DiFiglia M. Huntington disease. J Neuropathol Exp Neurol. 1998;57(5):369–384. 10.1097/00005072-199805000-00001

6. Zuccato C, Valenza M, Cattaneo E. Molecular mechanisms and potential therapeutical targets in Huntington’s disease. Physiol Rev. 2010;90(3):905–981. 10.1152/physrev.00041.2009

7. Saudou F, Humbert S. The Biology of Huntingtin. Neuron. 2016;89(5):910–926. 10.1016/j.neuron.2016.02.003

8. Bossy-Wetzel E, Petrilli A, Knott AB. Mutant huntingtin and mitochondrial dysfunction. Trends Neurosci. 2008;31(12):609–616. 10.1016/j.tins.2008.09.004

9. Shirendeb U, Reddy AP, Manczak M, et al. Abnormal mitochondrial dynamics, mitochondrial loss and mutant huntingtin oligomers in Huntington’s disease: implications for selective neuronal damage. Hum Mol Genet. 2011;20(7):1438–1455. 10.1093/hmg/ddr024

10. Martinez-Vicente M, Talloczy Z, Wong E, et al. Cargo recognition failure is responsible for inefficient autophagy in Huntington’s disease. Nat Neurosci. 2010;13(5):567–576. 10.1038/nn.2528

11. Wong YC, Holzbaur ELF. The regulation of autophagosome dynamics by huntingtin and HAP1 is disrupted by expression of mutant huntingtin, leading to defective cargo degradation. J Neurosci. 2014;34(4):1293–1305. 10.1523/JNEUROSCI.1870-13.2014

12. Yang J, Chen X, Xu H. SQSTM1/p62 droplet-mediated autophagosome formation: insights into Huntington disease. Autophagy. 2021;17(10):3256–3259. 10.1080/15548627.2021.1953820

13. Ravikumar B, Duden R, Rubinsztein DC. Aggregate-prone proteins with polyglutamine and polyalanine expansions are degraded by autophagy. Hum Mol Genet. 2002;11(9):1107–1117. 10.1093/hmg/11.9.1107

14. Brattås PL, Hersbach BA, Madsen S, Petri R, Jakobsson J, Pircs K. Impact of differential and time-dependent autophagy activation on therapeutic efficacy in a model of Huntington disease. Autophagy. 2021;17(6):1316–1329. 10.1080/15548627.2020.1760014

15. Pavese N, Andrews TC, Brooks DJ, et al. Progressive striatal and cortical dopamine receptor dysfunction in Huntington’s disease: a PET study. Brain. 2003;126(5):1127–1135. 10.1093/brain/awg119

16. Kish SJ, Shannak K, Hornykiewicz O. Elevated serotonin and reduced dopamine in subregionally divided Huntington’s disease striatum. Ann Neurol. 1987;22(3):386–389. 10.1002/ana.410220318

17. Chen JY, Wang EA, Cepeda C, Levine MS. Dopamine imbalance in Huntington’s disease: a mechanism for the lack of behavioral flexibility. Front Neurosci. 2013;7:114. 10.3389/fnins.2013.00114

18. Gurevich EV, Joyce JN. Distribution of dopamine D3 receptor expressing neurons in the human forebrain: comparison with D2 receptor expressing neurons. Neuropsychopharmacology. 1999;20(1):60–80. 10.1016/S0893-133X(98)00066-9

19. Clarkson RL, Liptak AT, Gee SM, Sohal VS, Bender KJ. D3 receptors regulate excitability in a unique class of prefrontal pyramidal cells. J Neurosci. 2017;37(24):5846–5860. 10.1523/JNEUROSCI.0310-17.2017

20. Frank S. Treatment of Huntington’s disease. Neurotherapeutics. 2014;11(1):153–160. 10.1007/s13311-013-0244-z

21. Huntington Study Group. Effect of deutetrabenazine on chorea among patients with Huntington disease: a randomized clinical trial. JAMA. 2016;316(1):40–50. 10.1001/jama.2016.8655

22. Harris KL, Kuan WL, Mason SL, Barker RA. Antidopaminergic treatment is associated with reduced chorea and irritability but impaired cognition in Huntington’s disease (Enroll-HD). J Neurol Neurosurg Psychiatry. 2020;91(6):622–630. 10.1136/jnnp-2019-322038

23. Saft C, Burgunder JM, Dose M, et al. Symptomatic treatment options for Huntington’s disease (guidelines of the German Neurological Society). Neurol Res Pract. 2023;5(1):61. 10.1186/s42466-023-00285-1

24. Citrome L. Cariprazine in schizophrenia: clinical efficacy, tolerability, and place in therapy. Adv Ther. 2013;30(2):114–126. 10.1007/s12325-013-0006-7

25. Roberts RJ, Findlay LJ, El-Mallakh P, El-Mallakh RS. Update on schizophrenia and bipolar disorder: focus on cariprazine. Neuropsychiatr Dis Treat. 2016;12:1837–1842. 10.2147/NDT.S97616

26. Kiss B, Horváth A, Némethy Z, et al. Cariprazine (RGH-188), a dopamine D3 receptor-preferring, D3/D2 dopamine receptor antagonist-partial agonist antipsychotic candidate: in vitro and neurochemical profile. J Pharmacol Exp Ther. 2010;333(1):328–340. 10.1124/jpet.109.160432

27. Németh G, Laszlovszky I, Czobor P, et al. Cariprazine versus risperidone monotherapy for treatment of predominant negative symptoms in patients with schizophrenia: a randomised, double-blind, controlled trial. Lancet. 2017;389(10074):1103–1113. 10.1016/S0140-6736(17)30060-0

28. Molnár MJ, Molnar V, Fedor M, et al. Improving mood and cognitive symptoms in Huntington’s disease with cariprazine treatment. Front Psychiatry. 2022;12:825532. 10.3389/fpsyt.2021.825532

29. Csehi R, Molnar V, Fedor M, et al. The improvement of motor symptoms in Huntington’s disease during cariprazine treatment. Orphanet J Rare Dis. 2023;18:375. 10.1186/s13023-023-02930-z

30. Gyertyán I, Kiss B, Sághy K, et al. Cariprazine (RGH-188), a potent D3/D2 dopamine receptor partial agonist, binds to dopamine D3 receptors in vivo and shows antipsychotic-like and procognitive effects in rodents. Neurochem Int. 2011;59(6):925–935. 10.1016/j.neuint.2011.07.002

31. Meier MA, Lemercier CE, Kulisch C, et al. The novel antipsychotic cariprazine stabilizes gamma oscillations in rat hippocampal slices. Br J Pharmacol. 2020;177(7):1622–1634. 10.1111/bph.14923

32. Gazdik ME, Fejes I, Tiszlavicz Á, et al. Cariprazine modulates intrinsic excitability and network dynamics of hippocampal neurons in a cell-type dependent manner. bioRxiv. 2026. 10.64898/2026.05.22.727184

33. Mertens J, Paquola ACM, Ku M, et al. Directly reprogrammed human neurons retain aging-associated transcriptomic signatures and reveal age-related nucleocytoplasmic defects. Cell Stem Cell. 2015;17(6):705–718. 10.1016/j.stem.2015.09.001

34. Victor MB, Richner M, Olsen HE, et al. Striatal neurons directly converted from Huntington’s disease patient fibroblasts recapitulate age-associated disease phenotypes. Nat Neurosci. 2018;21(3):341–352. 10.1038/s41593-018-0075-7

35. Mertens J, Reid D, Lau S, Kim Y, Gage FH. Aging in a dish: iPSC-derived and directly induced neurons for studying brain aging and age-related neurodegenerative diseases. Annu Rev Genet. 2018;52:271–293. 10.1146/annurev-genet-120417-031534

36. Drouin-Ouellet J, Lau S, Brattås PL, et al. REST suppression mediates neural conversion of adult human fibroblasts via microRNA-dependent and -independent pathways. EMBO Mol Med. 2017;9(8):1117–1131. 10.15252/emmm.201607471

37. Drouin-Ouellet J, Pircs K, Barker RA, Jakobsson J, Parmar M. Direct neuronal reprogramming for disease modeling studies using patient-derived neurons: What have we learned? Front Neurosci. 2017;11:530. 10.3389/fnins.2017.00530

38. Shrigley S, Pircs K, Barker RA, Parmar M, Drouin-Ouellet J. Simple generation of a high yield culture of induced neurons from human adult skin fibroblasts. J Vis Exp. 2018;(132):56904. 10.3791/56904

39. Pircs K, Drouin-Ouellet J, Horváth V, et al. Distinct subcellular autophagy impairments in induced neurons from patients with Huntington’s disease. Brain. 2022;145(9):3035–3057. 10.1093/brain/awab473

40. Danics L, Muralidharan C, Varga Á, et al. Phosphoproteomic profiling reveals post-translational dysregulation in Huntington’s disease patient-derived neurons. Cell Mol Biol Lett. 2026;31:129. 10.1186/s11658-026-00948-2

41. Li X, Hernandez I, Koyuncu S, et al. The anti-leprosy drug clofazimine reduces polyQ toxicity through activation of PPARγ. EBioMedicine. 2024;103:105124. 10.1016/j.ebiom.2024.105124

42. Reilmann R, Leavitt BR, Ross CA. Diagnostic criteria for Huntington’s disease based on natural history. Mov Disord. 2014;29(11):1335–1341. 10.1002/mds.26011

43. Uphoff CC, Drexler HG. Detecting mycoplasma contamination in cell cultures by polymerase chain reaction. Methods Mol Biol. 2011;731:93–103. 10.1007/978-1-61779-080-5_8

44. Riss TL, Moravec RA, Niles AL, et al. Cell Viability Assays. In: Assay Guidance Manual [Internet]. Bethesda (MD): Eli Lilly & Company and the National Center for Advancing Translational Sciences; 2013 [updated 2016 Jul 1]. https://www.ncbi.nlm.nih.gov/books/NBK144065/.

45. Livak KJ, Schmittgen TD. Analysis of relative gene expression data using real-time quantitative PCR and the 2(-Delta Delta C(T)) method. Methods. 2001;25(4):402–408. 10.1006/meth.2001.1262

46. Horvath S. DNA methylation age of human tissues and cell types. Genome Biol. 2013;14(10):R115. 10.1186/gb-2013-14-10-r115

47. Hannum G, Guinney J, Zhao L, et al. Genome-wide methylation profiles reveal quantitative views of human aging rates. Mol Cell. 2013;49(2):359–367. 10.1016/j.molcel.2012.10.016

48. Horvath S, Oshima J, Martin GM, et al. Epigenetic clock for skin and blood cells applied to Hutchinson Gilford Progeria Syndrome and ex vivo studies. Aging (Albany NY). 2018;10(7):1758–1775. 10.18632/aging.101508

49. Levine ME, Lu AT, Quach A, et al. An epigenetic biomarker of aging for lifespan and healthspan. Aging (Albany NY). 2018;10(4):573–591. 10.18632/aging.101414

50. Lu AT, Quach A, Wilson JG, et al. DNA methylation GrimAge strongly predicts lifespan and healthspan. Aging (Albany NY). 2019;11(2):303–327. 10.18632/aging.101684

51. Lu AT, Seeboth A, Tsai PC, et al. DNA methylation-based estimator of telomere length. Aging (Albany NY). 2019;11(16):5895–5923. 10.18632/aging.102173

52. Higgins-Chen AT, Thrush KL, Wang Y, et al. A computational solution for bolstering reliability of epigenetic clocks: implications for clinical trials and longitudinal tracking. Nat Aging. 2022;2(7):644–661. 10.1038/s43587-022-00248-2

53. Fejes, I., Pete, Z., Kováts, T. et al. EHR-AGE: measuring biological age based on medical history data. npj Aging (2026). 10.1038/s41514-026-00514-2

54. Zhang Y, Long JD, Mills JA, Warner JH, Lu W, Paulsen JS, et al. Indexing disease progression at study entry with individuals at-risk for Huntington disease. Am J Med Genet B Neuropsychiatr Genet. 2011;156B:751–763. 10.1002/ajmg.b.31232

55. Girgis RR, Slifstein M, D’Souza D, et al. Preferential binding to dopamine D3 over D2 receptors by cariprazine in patients with schizophrenia using PET with the D3/D2 receptor ligand [11C]-(+)-PHNO. Psychopharmacology (Berl). 2016;233(19-20):3503–3512. 10.1007/s00213-016-4382-y

56. Prokop S, Abranyi-Balogh P, Barti B, et al. PharmacoSTORM nanoscale pharmacology reveals cariprazine binding on Islands of Calleja granule cells. Nat Commun. 2021;12:6505. 10.1038/s41467-021-26757-z

57. Yardeni EH, Kiss DJ, Sanchez J, et al. The structure of the dopamine D3 receptor bound to cariprazine reveals principles for partial agonists with designed pharmacology. Sci Adv. 2026;12(35):eaef7411. 10.1126/sciadv.aef7411

58. Kiss B, Némethy Z, Fazekas K, et al. Preclinical pharmacodynamic and pharmacokinetic characterization of the major metabolites of cariprazine. Drug Des Devel Ther. 2019;13:3229–3248. 10.2147/DDDT.S188760

59. Tabrizi SJ, Leavitt BR, Landwehrmeyer GB, et al. Targeting huntingtin expression in patients with Huntington’s disease. N Engl J Med. 2019;380(24):2307–2316. 10.1056/NEJMoa1900907

60. Wild EJ, Tabrizi SJ. Therapies targeting DNA and RNA in Huntington’s disease. Lancet Neurol. 2017;16(10):837–847. 10.1016/S1474-4422(17)30280-6

61. Guo X, Disatnik MH, Monbureau M, Shamloo M, Mochly-Rosen D, Qi X. Inhibition of mitochondrial fragmentation diminishes Huntington’s disease-associated neurodegeneration. J Clin Invest. 2013;123(12):5371–5388. 10.1172/JCI70911

62. Xiao B, Deng X, Zhou W, Tan E-K. Flow cytometry-based assessment of mitophagy using MitoTracker. Front Cell Neurosci. 2016;10:76. 10.3389/fncel.2016.00076

63. Pircs K, Barker RA, Jakobsson J. Hunting out the autophagic problem in Huntington disease. Autophagy. 2022;18(12):3031–3032. 10.1080/15548627.2022.2069438

64. Beaulieu JM, Espinoza S, Gainetdinov RR. Dopamine receptors – IUPHAR Review 13. Br J Pharmacol. 2015;172(1):1–23. 10.1111/bph.12906

65. Wang D, Ji X, Liu J, Li Z, Zhang X. Dopamine receptor subtypes differentially regulate autophagy. Int J Mol Sci. 2018;19(5):1540. 10.3390/ijms19051540

